# Multiomics of graded β-cell ablation and insulin receptor blockade identifies BAT whitening as a β-cell loss–specific systemic response

**DOI:** 10.64898/2026.12.06.771326

**Authors:** Daniel Oropeza, Gabrielle Perron, Saghar Pahlavanneshan, Hector Gallart-Ayala, Valeriia Vartanova, Claudiane Guay, Marco Bruttini, Victor Gonzalez-Ruiz, Marilό Olivares-Vicente, Guido Sebastiani, Ola El Atab, Anne-Claude Gavin, Serge Rudaz, Francesco Dotta, Romano Regazzi, Julijana Ivanisevic, Timothy M. Frayling, Pedro L. Herrera

## Abstract

How the body distinguishes between the physical loss of a critical endocrine cell population and the impairment of its signalling is a fundamental yet poorly understood question in physiology. β-cell loss and impaired insulin signalling are processes that are clinically intertwined in diabetes but mechanistically distinct. Here we compared a quantitative mouse model of graded β-cell ablation with systemic insulin receptor blockade (S961) to define the whole-body metabolic and molecular consequences specific to β-cell loss. The graded ablation model recapitulates major metabolic transitions across stages of diabetes and defines the β-cell loss thresholds associated with metabolic failure. While both treatments engage overlapping stress responses, β-cell ablation drives profound whitening of brown adipose tissue (BAT), with collapse of mitochondrial programs, remodelling of lipid droplet organisation, and a discrete set of circulating and tissue level molecular signatures not reproduced by S961. Several β-cell loss-specific circulating proteins in mice were similarly altered in human type 1 and type 2 diabetes, identifying candidate biomarkers of β-cell loss. These findings reveal that β-cell loss elicits a distinct multi-organ response program in which BAT emerges as a major systemic responder, providing a framework for understanding adaptations to endocrine cell loss.

## Introduction

In diabetes, the loss of pancreatic insulin-secreting β-cells, or their functional failure, is a cornerstone of pathogenesis, resulting from autoimmune destruction in type 1 diabetes (T1D), or from metabolic stress centered on insulin resistance in type 2 diabetes (T2D) ^1–3^. Intensive research on β-cell death, dysfunction, and regeneration has largely overshadowed the analysis of whole-body physiological remodelling that unfolds as β-cell mass declines. This decline underlies the major disease stages shared between both T1D and T2D ^2–4^, and the systemic responses it engages may shape disease trajectory. A central unresolved question is how the body distinguishes the systemic consequences of β-cell loss from those of impaired insulin signalling. Consequently, despite extensive efforts to identify biomarkers of β-cell loss ^5,6^, clinical translation has remained limited. Moreover, quantitative β-cell loss thresholds associated with systemic metabolic failure throughout diabetic stages also remain poorly defined. To resolve this, we developed a transgenic mouse model enabling inducible, graded β-cell ablation across a controlled spectrum of β-cell deficit and performed a comprehensive multiomics analysis of systemic and organ-level responses, in direct comparison with systemic insulin receptor blockade. This design enabled us to define physiological thresholds of β-cell loss across diabetes stages, and to identify β-cell loss-specific systemic phenotypes with improved resolution, including profound BAT whitening and associated circulating and tissue molecular signatures that closely track β-cell mass decline. These findings provide a framework for understanding how endocrine cell loss remodels whole-body metabolism and organ crosstalk beyond the consequences of downstream signalling dysfunction.

## Results

### Diphtheria toxin dosing in *RIP-DTR* mice causes controlled β-cell mass decrements

To model incremental β-cell loss, we administered a single intraperitoneal injection of increasing doses of diphtheria toxin (DT; 1-120 ng) to 2-month-old *RIP-DTR* ^7^ male mice on a mixed genetic background. Within 10 days of DT administration (hereafter 10 dpDT), mice developed dose-dependent non-fasting hyperglycemia: 5 ng DT caused mild but significant hyperglycemia (12-15 mM), while 15, 30, and 120 ng DT induced severe hyperglycemia (>25 mM), with many mice exceeding the glucometer detection limit (33.3 mM; **Fig. 1a).** At 10 dpDT, DT dosing caused graded reductions in non-fasting whole pancreatic insulin content (PIC) and β-cell mass **(Fig. 1b-c),** with highly reproducible hyperglycemia across groups.

**Figure 1.**
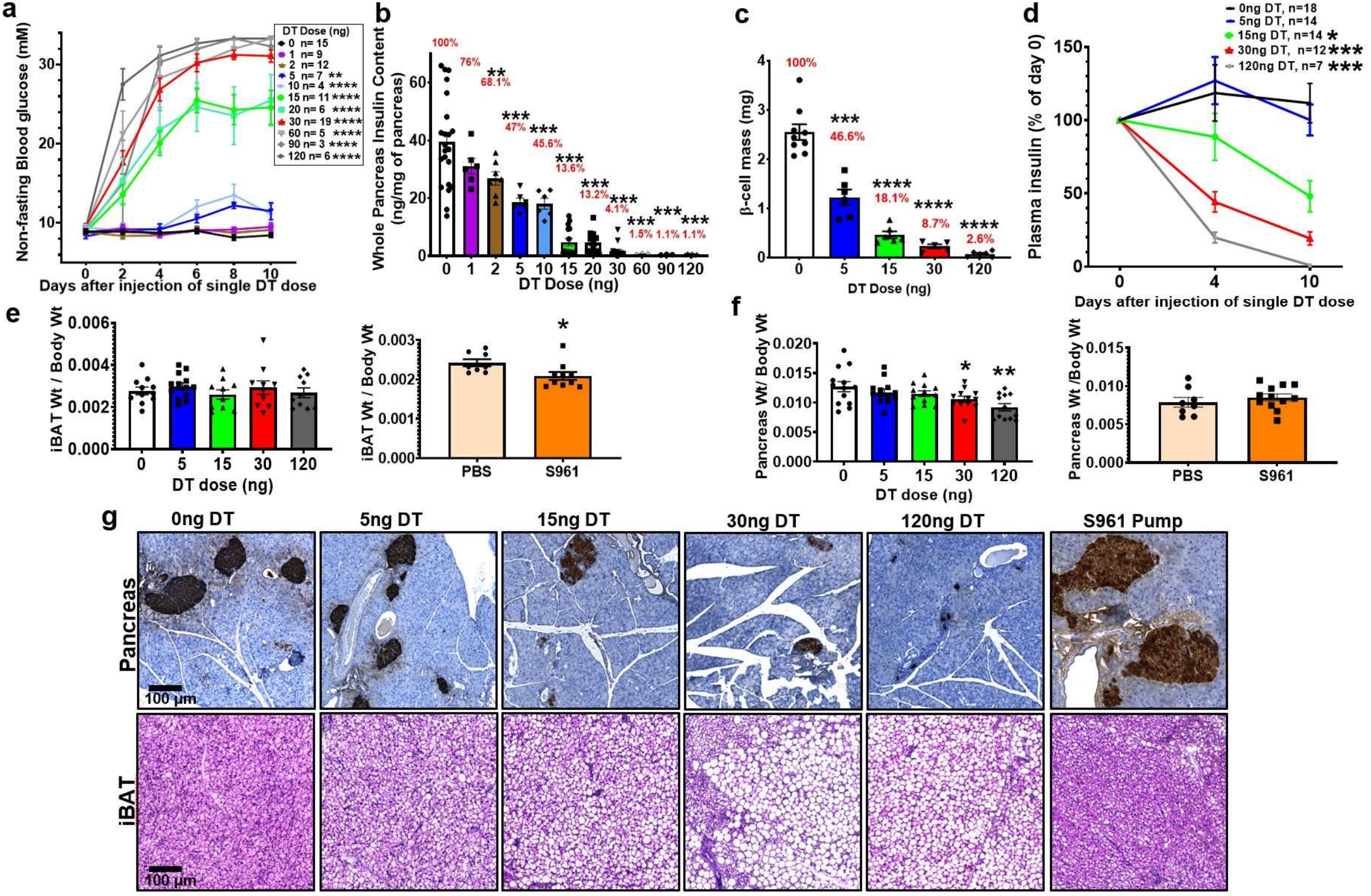
Graded β-cell ablation defines thresholds for diabetic phenotypes and reveals BAT whitening as a β-cell loss-specific response. **a-d**, Two-month-old male *RIP-DTR* mice received a single i.p. injection of DT and were analysed at 10 dpDT, or longitudinally where indicated. a, Blood glucose. b, Whole-pancreatic insulin content. **c**, β-cell mass. **d**, Plasma insulin. **e,f** iBAT (e) or pancreas weights (f) normalized by body weight following DT or S961 treatment. **g**, Representative insulin immunohistochemistry of pancreatic sections and H&E staining of iBAT (n= 4). All measurements were performed in the non-fasting state. Bar graphs were analysed by one-way ANOVA with Dunnett’s T3 multiple-comparisons test versus the 0ng DT control, or Welch’s two-sided t-test for PBS versus S961 comparisons. Time-course graphs are normalized to day 0 values and analysed by two-way ANOVA versus the 0 ng DT control; stars denote a significant time x treatment interaction; no multiple-testing correction was applied for these targeted comparisons. Data are mean ± s.e.m. * *P*<0.05, ** *P* <0.01, *** *P* <0.001, **** *P* <0.0001.

Because PIC and β-cell mass measurements require tissue collection, precluding longitudinal tracking, we hereafter refer to β-cell loss or ablation levels in male *RIP-DTR* mice as ∼50%, ∼85%, ∼95% and ∼99%, based on PIC values relative to control (**Fig. 1b**) corresponding to 5, 15, 30, and 120 ng DT, respectively.

### Thresholds of β-cell loss define systemic metabolic failure

We next quantified plasma hormones and metabolic parameters following graded β-cell ablation at 4 and 10 dpDT. Plasma insulin declined sharply relative to non-ablated controls and baseline day 0 values only after ∼85% β-cell loss, remaining detectable in ∼50% of mice even after ∼99% ablation **(Fig. 1d).**

Hyperglucagonemia developed after ∼85% β-cell loss and became severe after ∼95% loss, accompanied by increased pancreatic glucagon content, while plasma somatostatin was unaffected **(Extended Data Fig. 1a-c).** Plasma leptin decreased with increasing β-cell loss, reflecting progressive white adipose tissue (WAT) catabolism **(Extended Data Fig. 1d)**. Plasma β-hydroxybutyrate rose to 3.9 mM in a subset of mice after ∼95% β-cell loss **(Extended Data Fig. 1e)**, and glucosuria was significantly increased after ∼50% loss, becoming severe after ∼85% loss **(Extended Data Fig. 1f).**

Oral glucose tolerance tests at 10 dpDT revealed that ∼50% β-cell loss increases fasting glucose and causes pronounced glucose intolerance **(Extended Data Fig. 1g-h).** Fasting plasma insulin became largely undetectable only after ∼95% β-cell loss (**Extended Data Fig. 1i**), and *in vivo* glucose-stimulated insulin secretion was negligible after ∼85% loss (**Extended Data Fig. 1j**). Insulin tolerance tests suggested reduced insulin sensitivity after ∼95% β-cell loss **(Extended Data Fig. 1k)**, although severe baseline hyperglycemia likely contributed.

### β-cell ablation, but not S961, induces BAT whitening

To distinguish the effects of insulin signalling deficiency from those specific to β-cell loss, we compared graded β-cell ablation with systemic administration of the insulin receptor antagonist S961 ^8^. At 10 dpDT, β-cell ablation significantly reduced body weight, fat mass, and perigonadal WAT (pgWAT) weight, while lean mass and interscapular BAT (iBAT) weight were preserved **(Fig. 1e, Extended Data Fig. 1l-o).** Pancreas weight decreased significantly only after ∼95% β-cell loss **(Fig. 1f)**. S961 treatment recapitulated pgWAT loss **(Extended Data Fig. 1o**) and severe hyperglycemia (>25 mM, **Extended Data Fig. 7e**), but did not induce pancreatic atrophy and instead reduced iBAT weight (**Fig. 1e,f**). The absence of pancreatic atrophy with S961 is consistent with reports that pancreatic atrophy is more prominent in T1D than T2D ^9^ . Histological analysis confirmed pgWAT adipocyte contraction in both models, while liver and kidney showed no overt histological abnormalities at this time point (**Extended Data Fig. 1p**).

Graded β-cell ablation caused progressive iBAT whitening characterized by large unilocular lipid droplets (LDs), most pronounced at ∼99% β-cell loss but already evident at ∼85% loss (**Fig. 1g).** At ∼99% loss there was also nearly absent UCP1, and reduced MCT1 ^10^ protein levels (**Extended Data Fig. 1q,r)**. Conversely, S961-treated mice maintained multilocular iBAT morphology without overt whitening even after 30 days (**Fig. 1g, Extended Data Fig. 1q**). Declining β-cell mass disrupted intra-islet dynamics: compensatory proliferation was triggered in β- and δ-cells at ∼50% β-cell loss, while α-cells responded at ∼85% loss (**Extended Data Fig. 2a-b**). Cell size changes were also cell-type-specific: β-cells enlarged up to ∼85% loss before contracting, α-cells decreased in size after ∼85% loss, and δ-cells showed a sustained trend towards hypertrophy (**Extended Data Fig. 2c**). Given prior evidence linking adipose tissue to islet cell proliferation ^11^, we found that surgically removing iBAT (∼30% of total BAT mass) modestly but significantly attenuated α-cell proliferation after

∼95% β-cell loss (**Extended Data Fig. 2d**).

Together, these findings show that graded β-cell ablation in male *RIP-DTR* mice models key pathogenic transitions of diabetes **(Table 1),** and that β-cell loss-specific BAT whitening, together with attenuation of α-cell proliferation after partial iBAT removal, supports potential BAT-islet crosstalk not replicated by S961-mediated insulin receptor blockade.

**Table 1.**
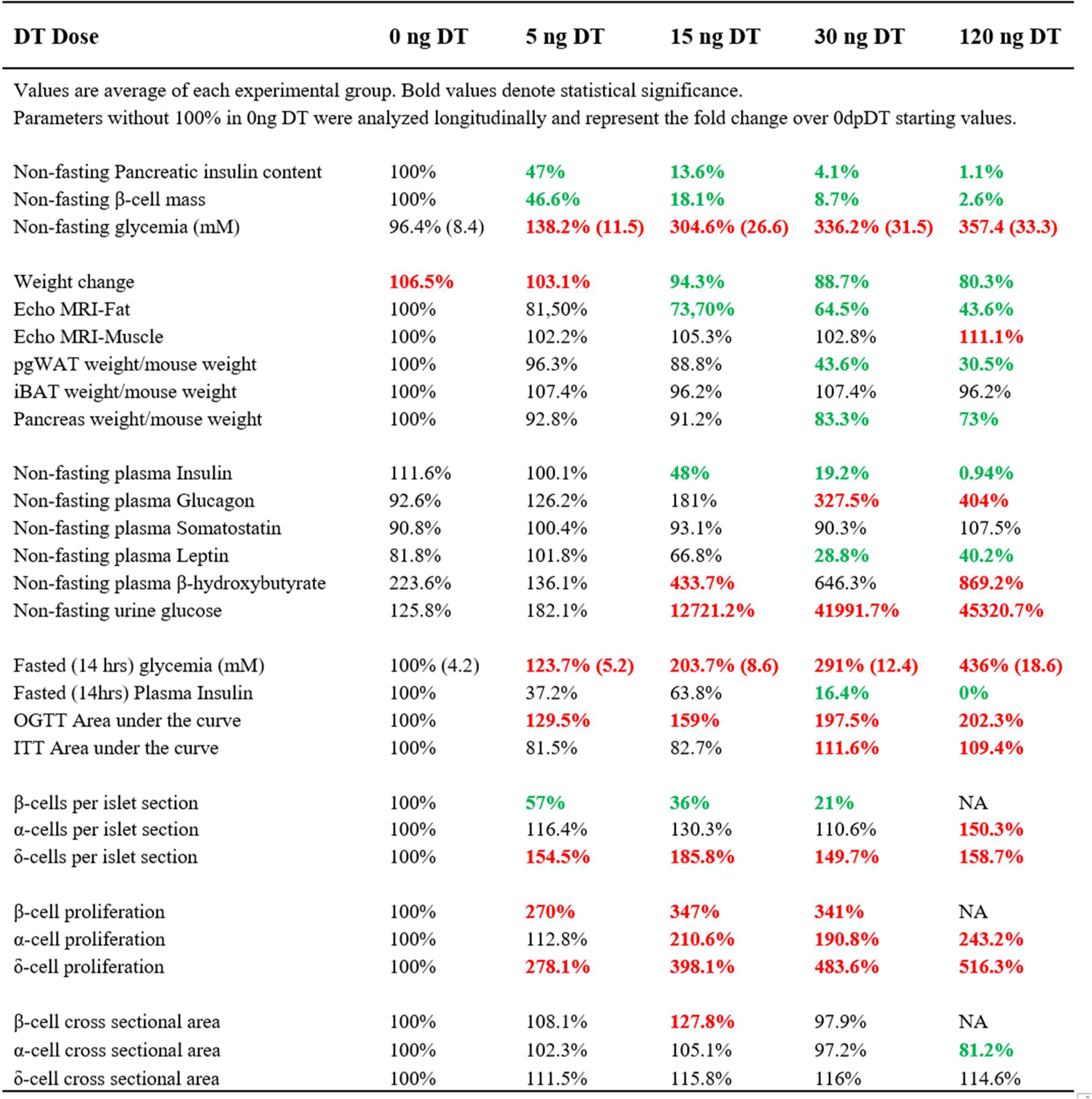
Physiological and metabolic parameters 10 days after β-cell ablation.

| **DT Dose** | **0 ng DT** | **5 ng DT** | **15 ng DT** | **30 ng DT** | **120 ng DT** |
|---|---|---|---|---|---|
| Values are average of each experimental group. Bold values denote statistical significance. |  |  |  |  |  |
| Parameters without 100% in 0ng DT were analyzed longitudinally and represent the fold change over 0dpDT starting values. |  |  |  |  |  |
| Non-fasting Pancreatic insulin content | 100% | **47%** | **13.6%** | **4.1%** | **1.1%** |
| Non-fasting β-cell mass | 100% | **46.6%** | **18.1%** | **8.7%** | **2.6%** |
| Non-fasting glycemia (mM) | 96.4% (8.4) | **138.2% (11.5)** | **304.6% (26.6)** | **336.2% (31.5)** | **357.4 (33.3)** |
| Weight change | **106.5%** | **103.1%** | **94.3%** | **88.7%** | **80.3%** |
| Echo MRI-Fat | 100% | 81,50% | **73,70%** | **64.5%** | **43.6%** |
| Echo MRI-Muscle | 100% | 102.2% | 105.3% | 102.8% | **111.1%** |
| pgWAT weight/mouse weight | 100% | 96.3% | 88.8% | **43.6%** | **30.5%** |
| iBAT weight/mouse weight | 100% | 107.4% | 96.2% | 107.4% | 96.2% |
| Pancreas weight/mouse weight | 100% | 92.8% | 91.2% | **83.3%** | **73%** |
| Non-fasting plasma Insulin | 111.6% | 100.1% | **48%** | **19.2%** | **0.94%** |
| Non-fasting plasma Glucagon | 92.6% | 126.2% | 181% | **327.5%** | **404%** |
| Non-fasting plasma Somatostatin | 90.8% | 100.4% | 93.1% | 90.3% | 107.5% |
| Non-fasting plasma Leptin | 81.8% | 101.8% | 66.8% | **28.8%** | **40.2%** |
| Non-fasting plasma β-hydroxybutyrate | 223.6% | 136.1% | **433.7%** | 646.3% | **869.2%** |
| Non-fasting urine glucose | 125.8% | 182.1% | **12721.2%** | **41991.7%** | **45320.7%** |
| Fasted (14 hrs) glycemia (mM) | 100% (4.2) | **123.7% (5.2)** | **203.7% (8.6)** | **291% (12.4)** | **436% (18.6)** |
| Fasted (14hrs) Plasma Insulin | 100% | 37.2% | 63.8% | **16.4%** | **0%** |
| OGTT Area under the curve | 100% | **129.5%** | **159%** | **197.5%** | **202.3%** |
| ITT Area under the curve | 100% | 81.5% | 82.7% | **111.6%** | **109.4%** |
| β-cells per islet section | 100% | **57%** | **36%** | **21%** | NA |
| α-cells per islet section | 100% | 116.4% | 130.3% | 110.6% | **150.3%** |
| δ-cells per islet section | 100% | **154.5%** | **185.8%** | **149.7%** | **158.7%** |
| β-cell proliferation | 100% | **270%** | **347%** | **341%** | NA |
| α-cell proliferation | 100% | 112.8% | **210.6%** | **190.8%** | **243.2%** |
| δ-cell proliferation | 100% | **278.1%** | **398.1%** | **483.6%** | **516.3%** |
| β-cell cross sectional area | 100% | 108.1% | **127.8%** | 97.9% | NA |
| α-cell cross sectional area | 100% | 102.3% | 105.1% | 97.2% | **81.2%** |
| δ-cell cross sectional area | 100% | 111.5% | 115.8% | 116% | 114.6% |

### Spontaneous hyperglycemia recovery associates with increased glucose uptake in BAT

To assess long-term outcomes of graded β-cell ablation, male *RIP-DTR* mice were monitored for 90 days without insulin therapy. ∼50% β-cell loss caused mild hyperglycemia that normalized within 30 dpDT **(Fig. 2a).** In contrast, ∼85-95% β-cell loss produced two distinct phenotypes: spontaneous recovery to normoglycemia (RECO), or sustained severe hyperglycemia >25 mM (SUST, **Fig. 2a**). ∼99% β-cell loss invariably resulted in persistent hyperglycemia. Spontaneous recovery was not observed in streptozotocin-treated mice, which instead exhibited prolonged unstable hyperglycemia **(Fig. 2b).**

**Figure 2.**
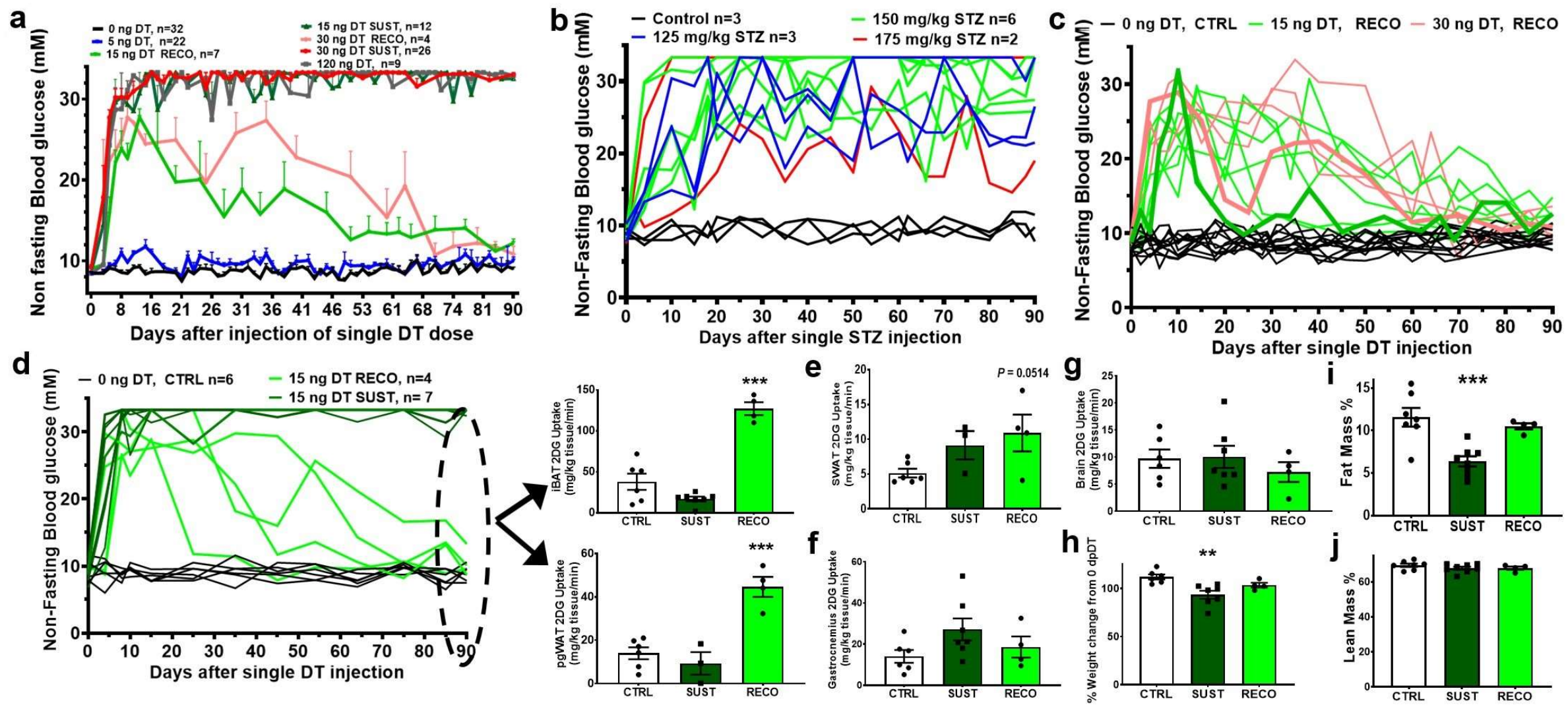
Long-term analysis of graded β-cell ablation defines thresholds for spontaneous recovery from severe hyperglycemia and reveals increased glucose uptake in adipose tissue. Two-month-old male *RIP-DTR* mice received a single DT injection or streptozotocin and were monitored for three months without insulin therapy. 5, 15, 30, and 120 ng of DT correspond to ∼50%, ∼85%, ∼95%, and ∼99% β-cell ablation, respectively. **a,** Non-fasting blood glucose measured longitudinally following DT injection. **b,** Non-fasting blood glucose measured longitudinally following a single high-dose streptozotocin injection. **c,** Individual glycemic trajectories of mice exhibiting spontaneous recovery (RECO) following β-cell ablation. **d,** Non-fasting blood glucose trajectories (left) and 2-deoxy-D-glucose (2DG) uptake measured under insulin-stimulated conditions in iBAT and pgWAT at 90 dpDT (right) in an independent cohort of RECO mice and mice with sustained hyperglycemia (SUST). **e,** 2DG uptake measured at 90 dpDT in subcutaneous WAT. **f,** 2DG uptake measured at 90 dpDT in gastrocnemius muscle. **g**, 2DG uptake measured at 90 dpDT in brain. **h**, Percent change in body weight relative to baseline (0 dpDT). **i**, EchoMRI fat mass at 90 dpDT. **j**, EchoMRI lean mass at 90 dpDT. Bar graphs were analysed by one-way ANOVA with Dunnett’s T3 multiple-comparisons test versus the 0 ng DT control. Data are mean ± s.e.m. ** *P* <0.01, *** *P*<0.001.

Although spontaneous normalization of hyperglycemia in mice has been attributed to compensatory β-cell proliferation ^12^, some RECO mice recovered from >30 mM within 10 days **(Fig. 2c, bold lines),** suggesting that mechanisms beyond β-cell proliferation may contribute. At 90 dpDT, RECO mice showed up to fourfold increased glucose uptake in iBAT and pgWAT, whereas SUST mice showed a trend towards reduced iBAT uptake **(Fig. 2d)**. No differences were observed in brain or skeletal muscle (**Fig. 2f,g**). Despite prolonged severe hyperglycemia and near-complete WAT loss in some cases, SUST mice maintained lean mass and relatively stable body weight (**Fig. 2h-j**). These findings identify β-cell loss thresholds of spontaneous recovery from hyperglycemia and suggest an unexpected capacity for adipose tissue metabolic reprogramming associated with hyperglycemia normalization following severe β-cell loss.

### BAT whitening after ablation reflects collapse of mitochondrial programs and LD remodelling

We next asked whether BAT from β-cell ablated mice exhibited a distinct molecular state associated with the whitened phenotype and if this is detected with circulating biomarkers. We performed plasma quadri-omics, multi-organ RNA-seq, and BAT targeted lipidomics at day 10, all from the same cohort (**Extended Data Fig. 7e**). First, we examined the organ bulk RNA-seq datasets (**Supplementary Tables 1-4**). Organs showed expected tissue-specific profiles and robust transcriptional responses to both treatments (**Extended Data Fig. 3a-c**). Across organs, β-cell ablation induced broader transcriptomic remodelling, with many more differentially expressed genes (DEGs; **Extended Data Fig. 3d,g**). 12-19% of DEGs were shared across major metabolic organs, with the strongest pathway concordance in muscle, BAT, and pgWAT (**Extended Data Figs. 3e, 4a,b**), indicating shared systemic adaptation alongside divergent tissue-specific responses. Pathway analyses revealed suppression of lipid metabolic and lipogenic processes in BAT and pgWAT with both β-cell ablation and S961, and in kidney predominantly with S961 (**Fig. 3a**). In contrast, mitochondrial programs were strongly suppressed in BAT and pgWAT after β-cell ablation but preserved in S961-treated BAT, while both treatments reduced them in gastrocnemius muscle (**Fig. 3b**). BAT expression of lipogenic enzymes (*Fasn*, *Scd1)* and *Mtor* was similarly suppressed by both treatments (**Fig. 3c**), indicating comparable inhibition of core insulin-responsive genes.

**Figure 3.**
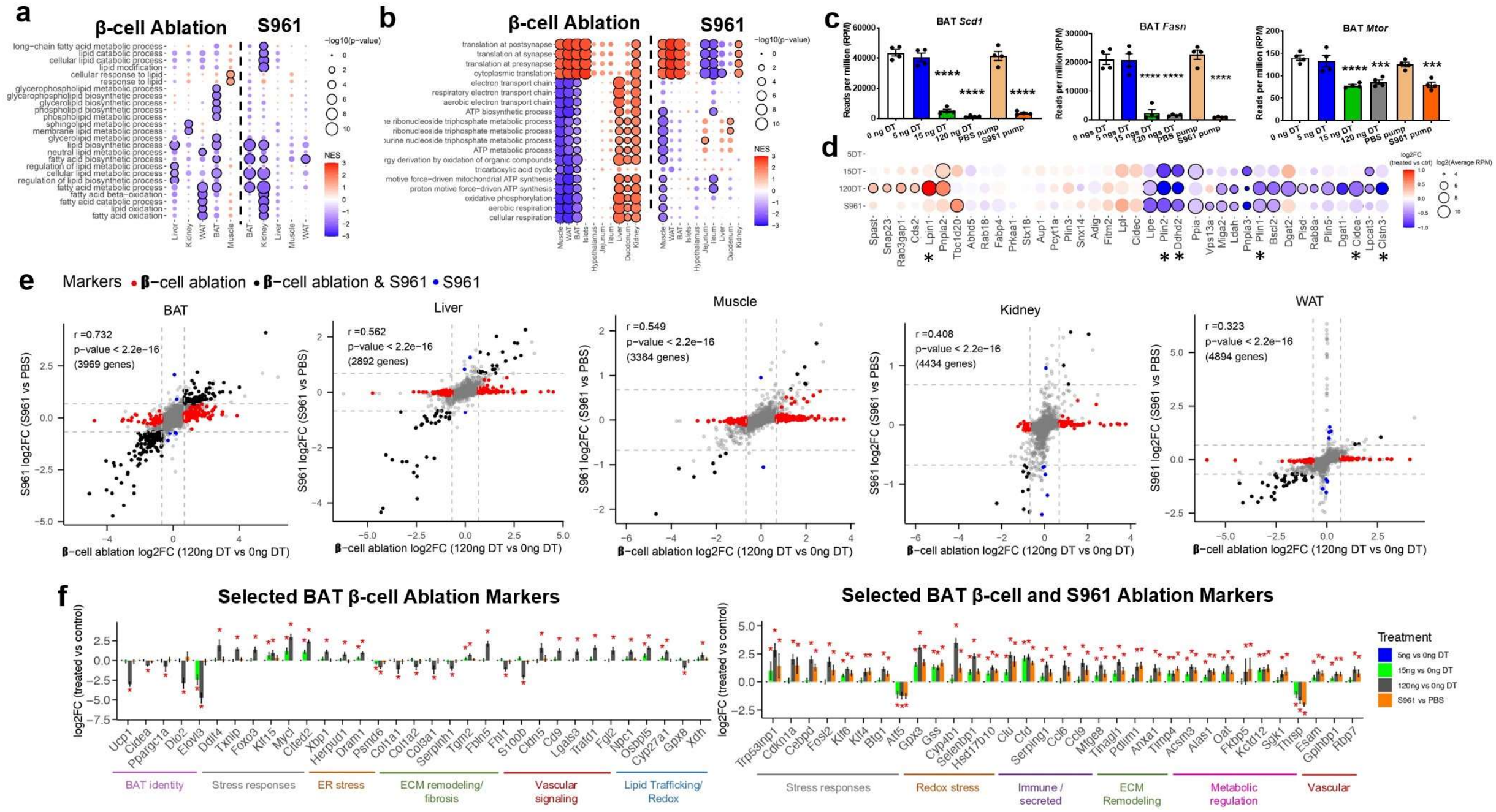
Multi-organ bulk RNA-seq profiling identifies β-cell ablation-specific collapse of BAT mitochondrial and lipid droplet organisation programs ten days after ablation. 5, 15, and 120 ng of DT correspond to ∼50%, ∼85%, and ∼99% β-cell ablation, respectively. **a,** Significantly enriched lipid-related Gene Ontology Biological Processes in mouse metabolic organs ten days after β-cell ablation (left) or S961 treatment (right), identified using GSEA. A black outline indicates significance (adjusted *P* < 0.05). **b,** Top biological processes with significant enrichment (adjusted *P* < 0.00001 and |NES| > 2.5) in at least one organ following β-cell ablation. **c,** Expression in reads per million of selected insulin responsive genes across treatment groups in BAT. Mean ± SEM is shown, and significance was determined using DESeq2. *** *P* <0.001, **** *P* <0.0001. **d,** BAT differential expression of curated lipid droplet organisation gene set (see methods). A black outline indicates significance (adjusted *P* < 0.05). The stars indicate genes that are β-cell ablation or β-cell ablation and S961 markers from (e). **e,** Correlation of log2 fold-changes in gene expression between 120 ng DT and S961 treatment relative to their respective controls in metabolic organs. n=4 for each experimental group, except for n= 1 in the 120 ng DT group in WAT. **f,** Differential expression of selected BAT gene markers. The y-axis shows the log2FC of expression comparing each treatment group to its respective control, stars denote significance. Error bars denote standard error of the log2FC estimate.

**Figure 4.**
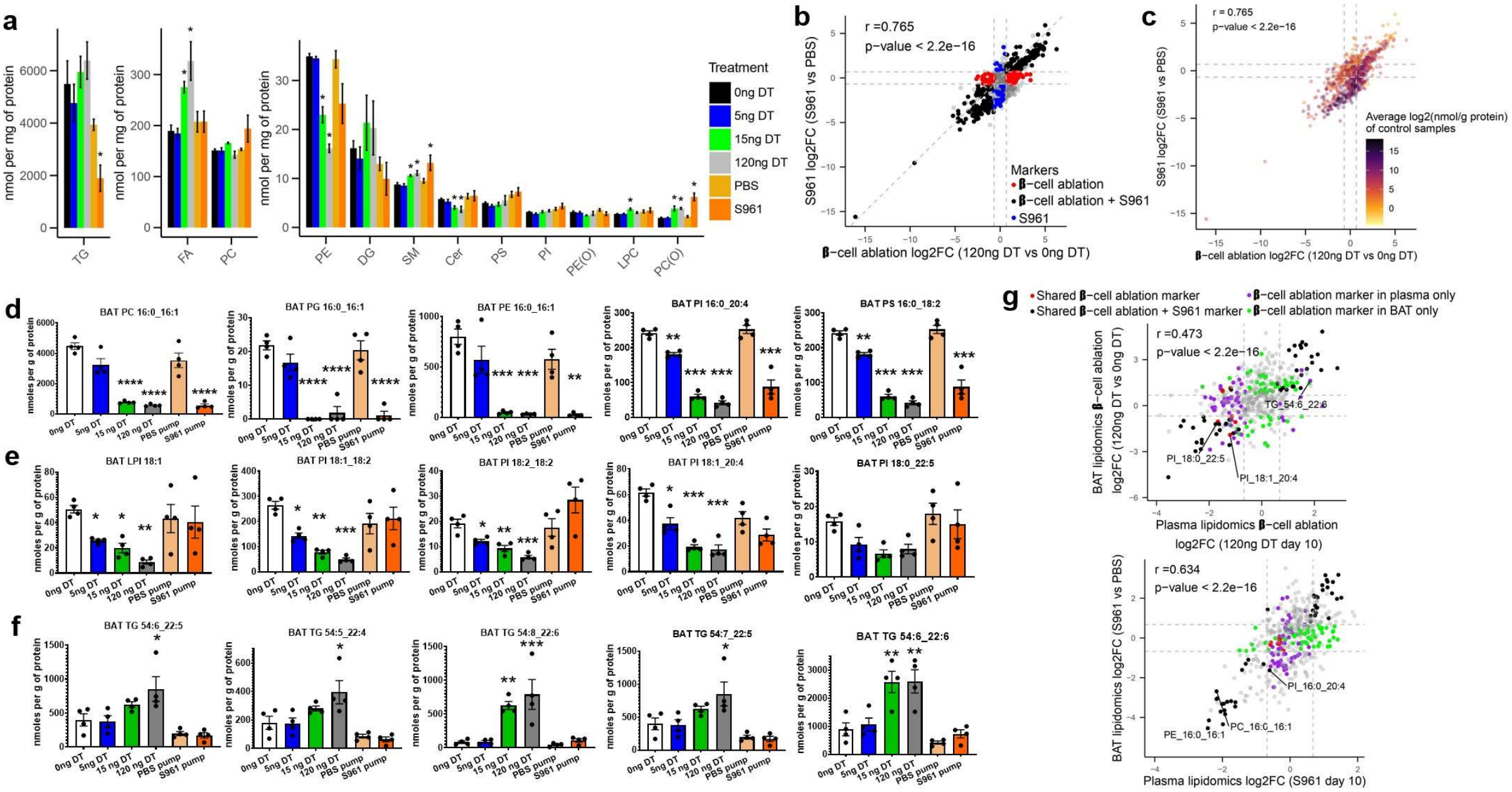
BAT lipidomics identifies β-cell loss–specific lipid remodelling starting with ∼50% β-cell ablation. 5, 15, and 120 ng of DT correspond to ∼50%, ∼85%, and ∼99% β-cell ablation, respectively. **a,** Total abundance of lipid classes across treatment groups. Data are mean ± s.e.m.; n= 4 per group. * Unadjusted *P* < 0.05 from linear modeling of the log-transformed total abundance per lipid class as a function of treatment group. **b,** Correlation of log2 fold-changes in BAT lipid abundance ten days after 120 ng DT and S961 treatment relative to respective controls, using the same mouse cohort as for plasma multiomics and organ bulk RNA-seq. **c,** Same data points as in (**b**), with color scale indicating average log2 abundance in controls (pooling 0ng DT and PBS-pump). **d,** Selected BAT phospholipids with reduced abundance following both β-cell ablation and S961 treatment. **e,** Selected BAT LPI and PI species showing β-cell ablation-specific gradual decrease. **f,** Selected BAT TG species with β-cell ablation-specific increased abundance. **g,** Correlation of log2 fold-changes between plasma and BAT lipid abundance ten days after 120ng DT or S961 treatment relative to respective controls.

In BAT, both treatments altered glycolysis and translation gene programs, whereas β-cell ablation induced a more severe transcriptional state characterized by suppressed mitochondrial, peroxisomal, and membrane transport pathways alongside induction of inflammatory, ER stress, and proliferation-associated programs (**Extended Data Fig. 4c**). Analysis of curated gene sets encoding membrane proteins and key metabolic regulators further resolved these differences. Membrane receptor profiling showed both treatments upregulated lipid, inflammatory and adrenergic receptors (*Lrp1, Ifngr1, Adra1a*) (**Extended Data Fig. 5a**). β-cell ablation additionally induced growth factor, adrenergic and cytokine-related receptor expression remodelling (*Ghr, Tspan4, Lifr, Adrb2*), in several cases detectable at ∼85% ablation. Membrane transporter profiling revealed coordinated remodelling of the BAT cell-substrate interface. Both treatments reduced *Glut4* and the BAT-enriched proton channel *Otop1*, while increasing fatty acid (FA), amino acid, and glycerol transporters (*Cd36, Fatp2, Aqp7, Lat2*) (**Extended Data Fig. 5a**). β**-**cell ablation further upregulated creatine and ion transporters (*Slc6a8/Crt, Slc8b1/Nckx6*), and reduced lactate, choline, and cholesterol transporters (*Slc16a1/Mct1, Abca1, Slc44a1/Chtl1*), consistent with decreased MCT1 protein (**Extended Data Fig. 1r**). Organellar transport profiling further distinguished ablation from S961. Both treatments downregulated ER/endolysosomal and nuclear envelope genes (*Tmem120a/b,* and *Adrm1)* (Extended Data Fig. 5a), while ablation decreased transcription of V-ATPase subunits and the ER Ca²⁺ pump *Atp2a2*, consistent with altered regulation of endolysosomal acidification and ER calcium homeostasis, respectively, processes that may influence LD turnover. Importantly, whereas both treatments reduced mitochondrial pyruvate and citrate carrier genes, β-cell ablation further suppressed mitochondrial transport and thermogenic components (*Slc25a20/Cact, Ucp1*) in accordance with nearly absent UCP1 protein levels (**Extended Data Fig. 1r**).

Consistent with metabolic pathway analysis, both treatments broadly suppressed BAT glycolytic, lipolytic, lipogenic, and FA oxidation genes (*Mgll, Pnpla3, Ddhd2, Cpt2*; **Extended Data Figs. 4b,c, 5b,c**), whereas β-cell ablation further reduced mitochondrial and lipid metabolism regulators (*Ppargc1a*, *Pparg*, *Gk*, *Abhd6)* and induced expression of genes consistent with lipid re-esterification and metabolic rewiring pathways (*Lpin1, Fdft1, Pdk4, Pck1, Hmgcs2*), consistent with adaptation to mitochondrial dysfunction.

Because BAT histology suggested multilocular LD fusion without reaching the size of WAT LDs (**Fig. 1g**), using a curated gene set, we found LD organisation genes were downregulated in both models but reached statistical significance only with β-cell ablation (**Extended Data Fig. 4d**). LD structural genes (*Pnpla3*, *Plin1*, *Plin2, Bscl2)* were downregulated by both treatments, while β-cell ablation specifically reduced *Cidea*, *Plin5,* and *Clstn3*, which encodes the BAT-enriched isoform *Clstn3b* that controls multilocularity ^13,14^.

To further resolve transcriptomic responses, we compared changes in gene expression between both treatments to define a core set of β-cell ablation-specific gene markers (strong changes with ablation, minimal with S961) and shared β-cell ablation and S961 markers exhibiting concordant changes across both conditions (see Methods, **Supplementary Table 4**). Across organs, BAT showed the highest correlation in gene expression between ∼99% β-cell ablation and S961 (**Fig. 3e**, **Extended Data Fig. 3f**), as well as when comparing with ∼85% ablation (data not shown). Over-representation analysis of shared BAT ablation and S961 gene markers further highlighted the broad biological processes affected by insulin receptor blockade (**Extended Data Fig. 5d**). Detailed examination of β-cell ablation and S961 BAT gene markers identified shared stress response programs involving growth arrest, complement signalling, and oxidative stress (**Fig. 3f**)*. Klf4/Klf6* and their target *Cdkn1a* were upregulated, consistent with activation of stress-associated cell cycle arrest programs ^15^. In contrast, β-cell ablation-specific markers captured the collapse of thermogenic identity: downregulated *Ucp1*, *Ppargc1a*, *Elovl3*, *Cidea,* and *Dio2*, and induction of stress-associated regulators *Foxo3, Mycl, Klf15, Cited2,* and *Xbp1 (***Fig. 3f**). The opposing regulation of *Dio2* between treatments further distinguishes thermogenic identity loss from preserved compensatory responses in S961-treated BAT. Notably, markedly decreased *S100b* aligns with impairment of the calsyntenin 3β–S100b axis sustaining sympathetic innervation ^16^.

ECM programs further distinguished the conditions (**Fig. 3f**), both treatments induced expression of genes involved in ECM adaptation *(Timp4, Tinagl1*), whereas β-cell ablation downregulated transcription of structural collagens and the collagen chaperone *Serpinh1*, while increasing *Fbln5* and *Tgm2*, indicating ECM remodelling that differs from a canonical fibrotic transcriptional response. Finally, WAT identity genes (*Lep, Nnat, Retn, Slc7a10*) remained minimally expressed (<10 RPM) even with ∼99% β-cell ablation.

Together, β-cell ablation induces a coordinated collapse of mitochondrial and thermogenic programs in BAT, accompanied by extensive remodelling of gene expression controlling membrane transport, organelle function, and LD architecture, but without upregulation of key markers of fibrosis or white adipocyte identity at 10 dpDT.

### BAT lipidomics identifies LPI and PI species as early signatures of β-cell loss

To determine whether BAT from β-cell-ablated mice exhibited structural lipid remodelling consistent with LD coalescence, we performed omics-scale targeted lipidomics ten days after treatment (**Supplementary Table 5**). The molecular landscape of the BAT lipidome was extensively remodelled following ∼85% β-cell ablation and S961, with a subset of species already significantly altered following ∼50% β-cell ablation **(Extended Data Fig. 6a,b).** Coordinated, class-specific changes were observed across conditions **(Extended Data Fig. 6c,d)** and were reflected in total class abundance. Triglycerides (TGs) showed a modest increase in abundance following β-cell ablation but significantly decreased with S961, while abundance of FAs and diacylglycerols selectively increased with ablation **(Fig. 4a**). Crucially, β-cell loss caused a coordinated depletion of membrane phospholipid classes PE, PI and PG, together with ceramides (**Fig. 4a, Extended Data Fig. 6d,e**). In contrast, both treatments reduced the abundance of LPE and LPG classes, while modestly enriching the SM and CL classes (**Fig. 4a, Extended Data Fig. 6d,e**). At the structural level, β-cell ablation preferentially increased TGs containing polyunsaturated fatty acyl chains and with 49-54 total acyl carbons, while depleting membrane phospholipids with saturated and monounsaturated acyl chains across PG, PI, and PC classes **(Extended Data Fig. 6f,h).** Together, these data are consistent with a shift in lipid composition from membrane phospholipids towards neutral lipid storage following β-cell loss.

As done previously with the bulk RNA-seq data, we compared the changes in abundance of the BAT lipidome between ∼99% β-cell ablation and S961 treatment **(Fig. 4b)**. The largest increases following β-cell ablation occurred among highly abundant BAT lipid species **(Fig. 4c).** Despite the high correlation between treatments, we also identified a set of β-cell ablation-specific BAT lipid markers, alongside shared markers **(see methods, Supplementary Table 5).** Among specific lipid markers, three key patterns emerged. First, both treatments strongly depleted phospholipid species containing saturated or monounsaturated 16-carbon acyl chains across multiple phospholipid classes, in line with strong suppression of *Fasn* and *Scd1* expression, with some species falling below detection limit including PC 16:1_16:1 and PG 16:0_16:1 (**Fig. 4d)**. Second, β-cell ablation specifically depleted PI species and one LPI species containing 18-carbon acyl chains with 0-2 double bonds, with statistically significant changes already evident at ∼50% β-cell loss that closely tracked graded β-cell ablation levels (**Fig. 4e, Extended Data Fig. 6g**). Third, polyunsaturated TGs with 54 total acyl carbons and 22-carbon acyl chains selectively increased after ∼85% β-cell ablation (**Fig. 4f**).

These findings identify specific BAT PI and LPI lipid species as low-threshold signatures of β-cell mass decline, emerging at a lower degree of ablation than widespread metabolic and transcriptomic remodelling, as almost no genes showed changes across organs at ∼50% β-cell ablation (**Extended Data Fig. 3g**).

### Plasma quadri-omics identifies diabetes-associated systemic signatures of β-cell loss

To determine whether β-cell loss generates specific circulating molecular signatures, we performed plasma quadri-omics over the first 10 days after treatment. Before analysing graded β-cell ablation, we first asked whether our model recapitulates circulating signatures associated with diabetes. We performed a pilot experiment using four separate mouse cohorts, one for each omics analysis, with ∼99% β-cell ablation at 10 dpDT using untargeted metabolomics, untargeted lipidomics, proteomics, and miRNA sequencing (**Extended Data Fig. 7a, Supplementary Table 6**). Consistent with severe diabetes, metabolomics revealed increased plasma hexoses and stress-associated 3α,5β tetrahydrocortisol, and 2-aminoadipic acid, a metabolite linked to T2D risk and β-cell function ^17^. Steroid hormones 20α-dihydroprogesterone and dehydroepiandrosterone (DHEA) were reduced, consistent with altered steroidogenesis. Circulating DHEA is reduced in T2D and improves glycemia of diabetic mice ^18,19^.

Untargeted lipidomic analysis revealed sulfated phytosterols within the top five increased lipids (**Extended Data Fig. 7a,c**). Although their metabolic roles are poorly characterized, related molecules cholesterol sulfate and sitosterol are elevated in circulation in diabetes and linked to glucose homeostasis and β-cell protection ^20–22^, highlighting sulfated phytosterols as previously unrecognized diabetes-associated circulating molecules. All quantified ceramide species were reduced, highlighting alterations in a lipid class extensively implicated in diabetes pathogenesis ^23,24^. Proteomics identified increases in BPIFA2, ALDOB and MBL2, proteins associated with metabolic stress and diabetes ^25–28^. All significantly increased circulating miRNAs have been reported to be more abundant in circulation in T1D, T2D, or mouse models of β-cell loss, including miR-133a-3p and miR-1a-3p ^29–34^. These results show that severe β-cell ablation recapitulates coordinated, diabetes-relevant changes across plasma omics layers, validating this model for the systematic identification of β-cell loss-specific circulating biomarkers.

### Multiomics identifies coordinated circulating responses specific to β-cell loss

Leveraging the dose-dependent resolution provided by graded β-cell ablation to improve identification of β-cell loss-specific signals, we performed plasma quadri-omics at 0, 4 and 10 days after treatments using samples from the same cohort analysed by the multi-organ RNA-seq and BAT targeted lipidomics (**Extended Data Fig. 7e, Fig. 5**). Molecular profiles were comparable among groups at baseline day 0, although circulating miRNAs showed greater variability (**Extended Data Fig. 7f**). Both β-cell ablation and S961 induced broad remodelling of the circulating lipidome, metabolome and proteome (**Extended Data Fig. 7g**). Linear mixed-effects modeling identified hundreds of plasma molecules with significantly altered trajectories following β-cell ablation (adjusted *P*<0.1, **Fig. 5a, Supplementary Tables 7-10**), whereas fewer molecules reached significance with S961. This is consistent with broader physiological responses following β-cell ablation beyond those caused by impaired insulin signalling. Notably, pgWAT showed near-complete depletion in three out of four mice with ∼99% β-cell ablation, whereas S961-treated mice retained substantial pgWAT despite comparable hyperglycemic stress, as indicated by increased circulating hexoses and decreased glycerol with both treatments (**Fig. 5d**).

**Figure 5.**
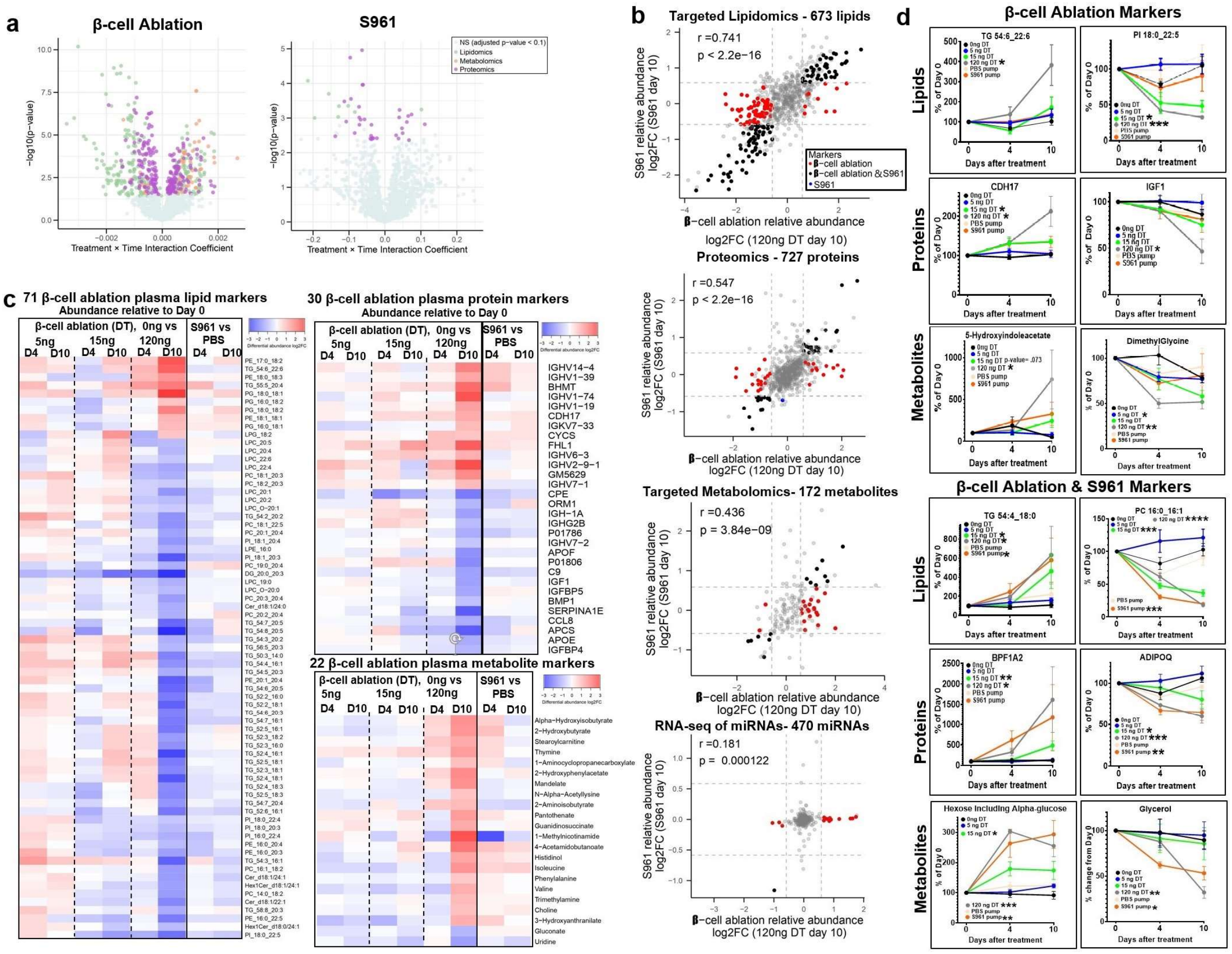
Multiomics identifies β-cell loss–specific circulating molecules distinct from those induced by insulin receptor blockade. 5, 15, and 120 ng of DT correspond to ∼50%, ∼85%, and ∼99% β-cell ablation, respectively. **a,** Volcano plots showing treatment × time interaction coefficients and statistical significance from linear mixed-effects models applied to plasma lipids, metabolites, and proteins after graded β-cell ablation or S961 treatment. Each dot represents an individual molecular feature; those with adjusted *p* < 0.1 are colored by omics class. **b,** Correlation of log2-transformed fold-change ratios (FC/FC) in plasma omics abundance between 120 ng DT and S961 treatment, relative to their respective controls. For β-cell ablation, FC/FC = (day 10 / day 0 of 120 ng DT) / (day 10 / day 0 of 0 ng DT). For S961, FC/FC = (day 10 / day 0 of S961) / (day 10 / day 0 of PBS). **c,** Heatmaps showing abundance changes of β-cell ablation plasma markers, expressed as log2-transformed FC/FC. **d,** Time-course trajectories of selected β-cell ablation-specific plasma markers and shared β-cell ablation and S961 markers. Data are normalized to day 0 values and shown as mean ± s.e.m. (n= 4 per group). Statistical significance of two-way ANOVA versus the corresponding control is indicated (time x treatment interaction); no multiple-testing correction was applied for these targeted comparisons. \**P* < 0.05, \*\**P* < 0.01, \*\*\**P* < 0.001. Note: 5-hydroxyindoleacetate and dimethylglycine did not meet the inclusion thresholds for β-cell ablation markers in the main cohort but were validated in an independent cohort (**Extended Data Figure 10c**).

Following similar selection criteria as with the organ transcriptomic and BAT lipidomic datasets, we next defined circulating markers that were specific to β-cell ablation or shared between treatments (see Methods, **Fig. 5b-d, Extended Data Fig. 8a,b**). Given their higher baseline variability, miRNA markers were identified using separate analyses at each time point (see Methods, **Extended Data Fig. 9**). β-cell ablation-specific markers were identified across all four omics layers, most of which changed predominantly with ∼99% ablation, including metabolites (2-hydroxybutyrate, leucine), lipids (different LPC species), proteins (CYCS), and all miRNA markers, consistent with late-stage metabolic disruption (**Fig. 5b-d, Extended Data Figs. 9c, 10a, 11e**). However, a subset displayed graded responses tracking β-cell ablation levels across metabolites (dimethylglycine, 5-hydroxyindole acetate), lipids (TG 54:6_22:6, PI 18:0_22:5), and proteins (IGF1, CDH17); with some extending to the ∼50% ablation group, including thymine, BMP1 and FHL1 (**Fig. 5d, Extended Data Fig. 10b)**. Selected lipids and metabolites with graded responses were reproduced in an independent validation cohort, including dimethylglycine, 5-hydroxyindole acetate, and LPC 20:4 (**Extended Data Fig. 10c**), in addition to many markers across the four omics layers showing similar changes in the pilot experiment (**Extended Data Fig. 7b**). Targeted lipidomics further confirmed increased sitosterol sulphate following β-cell ablation (**Extended Data Fig. 7d**). Several β-cell ablation-specific markers were already significantly altered at day 4, including dimethylglycine, PI 18:1_20:3, and CCL8 **(Extended Data Fig. 8c-e)**, indicating that systemic molecular responses arise shortly after β-cell loss and before maximal hyperglycemia.

We next examined coordinated changes across metabolite classes, lipid classes and protein families to identify broader biological patterns associated with β-cell loss. Although no metabolite class or pathway reached statistical significance (**Extended Data Fig. 11a,b**), β-cell ablation specifically altered multiple key components of one-carbon and methyl donor metabolism, tryptophan metabolism, and nucleotide metabolism, including dimethylglycine, choline, 5-hydroxyindole acetate, uridine, and thymine (**Fig. 5c**). In parallel, β-cell ablation caused coordinated changes in circulating phospholipids, including increases in PE(O), PG, and CL classes and reductions in membrane-associated PC and LPC lipids (**Extended Data Fig. 11c,d**). Monoacylglycerols and diacylglycerols also showed consistent decreases across ablation levels while the opposite effect was observed with S961 treatment, supporting a broader shift in systemic lipid utilisation. Although pathway analysis of the plasma proteome identified no significantly enriched β-cell loss-specific pathway **(Extended Data Fig. 12a),** distinct responses to β-cell loss were observed across apolipoprotein, IGFBP and serpin protein families. This included specific decreases in circulating APOE, APOF, APOB-100, IGFBP3-5 and SERPINA1E (**Extended Data Fig. 12c,d**). Several β-cell loss-specific plasma protein markers showed concordant gene expression changes in peripheral organs, including decreased expression of *Apof* and *Bmp1* in liver and *Igfbp5* in muscle (**Extended Data Fig. 12b**), supporting a tissue contribution to the circulating signatures. Despite severe hyperglycemia, complementary plasma cytokine profiling in an independent cohort (**Supplementary Table 11**) revealed no statistically significant changes in canonical inflammatory cytokines with severe β-cell ablation (data not shown), but in contrast showed increased plasma IGFBP1 with both treatments (**Extended Data Fig. 12e**). *Igfbp1* expression was strongly induced in liver by both treatments, alongside a marked increase in hepatic IGFBP1 protein following β-cell ablation (**Extended Data Fig. 12f,g**). Thus, whereas reductions in IGF1 and IGFBP3–5 formed part of the β-cell loss-specific circulating signature, the increase in hepatic and circulating IGFBP1 represented a shared response to severe disruption of insulin signalling. Together, these analyses define a coordinated circulating response to β-cell loss that extends beyond the molecular consequences shared with insulin receptor blockade. This response emerges shortly after ablation, scales with the extent of β-cell depletion and encompasses interconnected changes in intermediary metabolism, phospholipid and lipoprotein composition, and the systemic IGF1–IGFBP network.

### β-cell loss-specific circulating signatures reflect BAT remodelling and human diabetes

Finally, we assessed whether the circulating molecular signatures identified following β-cell ablation reflected BAT remodelling and were conserved in human diabetes. Several plasma β-cell ablation-specific lipid markers mirrored the changes observed in BAT, including TG 54:6_22:6 and PI 18:0_22:5, which displayed closely matched responses with ∼85% and ∼99% β-cell ablation (**Fig. 4e–g**, **Fig. 5c,d**). These observations are consistent with BAT contributing to the circulating lipid signature associated with β-cell loss. To assess the translational relevance of these findings, we next compared the β-cell ablation-specific plasma signatures with human diabetes datasets. Consistent with the pilot experiment, many β-cell ablation-specific plasma markers showed similar directional changes in patients with diabetes, including dimethylglycine, IGF1 and miR-215 ^32,35–37^ . To further assess this, we analysed the plasma proteomics datasets from patients with T1D and T2D included in the UK Biobank (300 proteins shared with our mouse dataset, **Supplementary Table 12**). Despite differences in proteomic platforms, disease stage and species, there was a modest but significant concordance between T1D and T2D datasets and the β-cell ablation-induced protein changes in our mouse plasma proteomics dataset, while S961-induced changes did not reach significance (**Fig. 6**). Several β-cell ablation-specific plasma protein markers, including CDH17 and APCS, exhibited concordant directional changes across mouse and human datasets, supporting the translational relevance of the circulating molecular signatures identified following β-cell loss.

**Figure 6.**
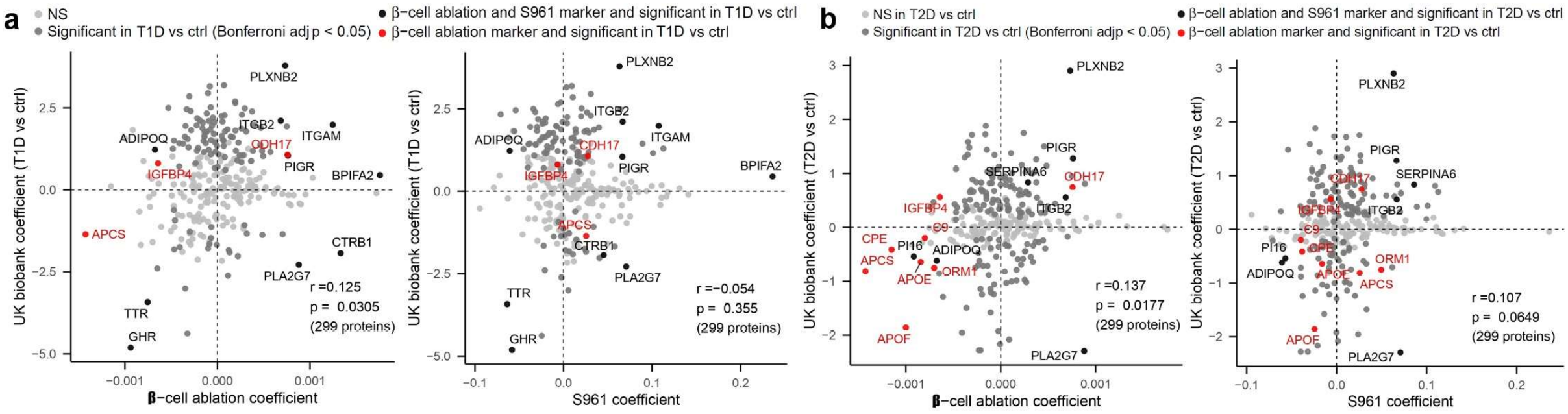
Changes in plasma protein abundance in mice with β-cell ablation or S961 treatment compared with plasma proteomes of human T1D and T2D patients. a, Correlation of mouse plasma proteomics β-cell ablation treatment × time interaction coefficients with the corresponding coefficients of T1D patients (n=82, n=46542 for controls) from the UK Biobank proteomics dataset (see Methods). Red dots indicate mouse β-cell ablation-specific plasma protein markers (Figure 5c) also significantly altered in T1D patients (Bonferroni adjusted *P* < 0.05); black dots indicate shared β-cell ablation/S961 protein markers (Extended Data Fig. 8a) also significantly altered in T1D patients. Dark grey dots indicate proteins significantly altered in T1D patients that are not mouse plasma protein markers. Light grey dots indicate proteins not significantly changed in T1D patients. **b,** Same comparisons as in (**a**), comparing mouse plasma proteins after β-cell ablation or S961 treatment with plasma proteomics data of T2D patients (n=2161, n=46542 for controls) in the UK Biobank dataset.

## Discussion

This study consolidates decades of rodent β-cell ablation research into a unifying framework integrating graded β-cell loss with comprehensive systemic phenotyping. Graded ablation defines β-cell loss thresholds demarcating physiological transitions between diabetic stages, while improving dose-dependent resolution of β-cell loss-specific phenotypes including molecular signatures that track β-cell mass decline. Among these, BAT whitening emerges as the most prominent phenotype, and although the molecular mediators remain undefined, three independent observations —BAT whitening, attenuation of α-cell proliferation after iBAT removal, and augmented BAT glucose uptake in RECO mice— are consistent with BAT–islet crosstalk during severe β-cell stress.

Our results align with previous BAT whitening reports in other β-cell loss models. Although the degree of BAT whitening can vary —with STZ causing a drastic unilocular LD phenotype while NOD mice present lipid accumulation without overt multilocular LD fusion— both models consistently downregulate thermogenic and BAT identity genes, including *Ucp1*, *Dio2*, and *Cidea*, without altering interscapular BAT weight^38,39^. Importantly, this phenotype diverges from transgenic insulin signalling inhibition. Inducible knockout of the insulin receptor (with or without co-deletion of the Igf-1 receptor) in adult adipose tissue using the *Adiponectin-CreERT* line causes significant reduction in interscapular BAT without inducing whitening, despite severe hyperglycemia^11^ . This parallel to our S961-treated mice reinforces that BAT whitening is a specific signature of β-cell loss rather than a mere consequence of insulin signalling deficiency.

At the molecular level, β-cell loss-specific BAT whitening represents a distinct pathological state. Although BAT whitening has been attributed to increased lipogenesis^40^, our data reveal BAT lipid accumulation despite profound suppression of lipogenic genes. Disruption of the multilocularity-enforcing LD architecture triggered by β-cell loss could promote LD fusion. Severe mitochondrial dysfunction, together with trace lipogenesis and re-esterification of circulating fatty acids, may provide sufficient substrate to drive this process. Insulin signalling deficiency may contribute to initial LD structural destabilization by decreasing key LD proteins including PLIN1 and PLIN2. β-cell ablation further reduced *Clstn3* and *S100b,* consistent with disruption of the calsyntenin 3β–S100b innervation axis and downregulation of the isoform *Clstn3b* that structurally enforces brown adipocyte multilocularity^13,14^. Together with depletion of phospholipids associated with LD structure, these changes suggest that BAT whitening is an active LD remodelling process rather than passive TG overload. β-cell ablation induces a remodelled BAT transcriptional state characterized by loss of multilocular thermogenic identity without acquisition of a white adipocyte transcriptional program, reflecting metabolic reprogramming rather than lineage conversion. Recent work has shown that mitochondrial dysfunction can drive LD expansion and mild BAT whitening ^41^. Our findings extend this concept by linking profound collapse of mitochondrial gene programs with severe BAT whitening that is specific to β-cell loss, identifying it as a disease-associated systemic adaptation rather than an isolated consequence of mitochondrial perturbation.

Collectively, these findings, particularly the β-cell loss-specific disruption of the calsyntenin 3β–S100b axis, suggest that β-cells regulate the structural organisation of brown adipocyte lipid droplets. Approximately 50% β-cell loss selectively depleted lipid droplet-associated PI phospholipids^42,43^, whereas major transcriptional changes occurred only after more extensive β-cell ablation. This identifies BAT PI/LPI remodelling as a low-threshold molecular signature of β-cell loss. More broadly, depletion of BAT PI species is notable in light of evidence that another PI species, PI 18:1_18:1, is a stress-protective lipokine depleted during diverse cytotoxic conditions^44^. In contrast, circulating LPI species have been reported to increase following β-cell loss in mice and humans, where they may potentiate insulin secretion^45^.

Although our study was performed exclusively in male mice housed at 22°C, whether β-cell loss-induced BAT whitening is similarly conserved in females or under thermoneutrality remains to be established.

At the systemic level, our multiomics analyses reveal β-cell loss-specific circulating signatures mirroring tissue remodelling, including lipid species concordant between BAT and plasma. This provides a basis for future diagnostics, as chemically and functionally diverse circulating factors (metabolites, lipids, miRNAs, and proteins) could be integrated to detect the loss of specific cell populations. The concordance between mouse and human diabetes plasma proteomes further strengthens the translational relevance of these findings. Moreover, because BAT is most abundant during infancy and childhood^46^ and has not, to our knowledge, been systematically analysed in children with T1D, our findings raise the possibility that BAT whitening may occur in paediatric T1D.

After years of β-cell ablation research, our findings reveal that the systemic biology of β-cell loss itself can be dissected, opening new opportunities for therapeutic strategies targeting the consequences of endocrine cell loss beyond restoring insulin secretion or signalling.

## Supporting information

Suppl Table 1- RNAseq organs Raw counts

Suppl Table 2- RNAseq organs RPM

Suppl Table 3- RNAseq GSEA GO

Suppl Table 4- RNAseq organs DGEA

Suppl Table 5-BAT lipidomics

Suppl Table 6-Pilot Plasma Omics

Suppl Table 7- Main Plasma Metabolomics

Suppl Table 8- Main Plasma Lipidomics

Suppl Table 9- Main Plasma miRNAseq

Suppl Table 10- Main Plasma Proteomics

Suppl Table 11- Plasma Cytokine screening

Suppl Table 12- UK biobank plasma proteomics

Supplementary Info- Raw data for graphs

## Data availability

Raw and processed sequencing data will be deposited in the NCBI Gene Expression Omnibus (GEO) and made public at the time of publication. Any additional information required to reanalyse the data reported in this paper is available from the lead contact upon request.

## Code availability

The code used to generate the analyses in this manuscript is staged on Zenodo at https://zenodo.org/records/20835133. For the analysis if UK Biobank data, code for defining diabetes, linking to protein data and running analyses is available in the CDGG Github repository : https://github.com/CDGG-unige (currently private but can be made public).

## Acknowledgments

We want to thank Berivan Polat for technical help with mouse work, and Lluis Fajas Coll, Carles Canto, Bart Deplancke, Lucille Delisle, Eva Bru-Tari, Fabrizio Thorel and Marta Perez-Frances for valuable feedback on the manuscript.

## Author contribution

D.O. and P.L.H. envisioned the study and designed the research. D.O. performed all experiments and analysed data. G.P. performed all bioinformatics analyses. M.B. analysed miRNA-seq data. S.P. performed insulin tolerance tests and histological analysis of endocrine cell dynamics. V.V. performed histological analysis of endocrine cell dynamics and plasma glucagon, leptin and insulin measurements. T.M.F. analysed UK Biobank data. M.O-V. performed plasma cytokine array and histological analysis of endocrine cell dynamics. H.G-A. and J.I. performed and analysed untargeted and targeted lipidomics and targeted metabolomics. V.G-R. and S.R. performed plasma untargeted metabolomics in pilot experiment. G.S. and F.D. provided protocol for plasma miRNA-seq. O.E. and A.G. provided useful discussion for lipidomics data. C.G. and R.R. performed pilot plasma miRNA-seq experiment. D.O. and P.L.H. wrote, and all authors reviewed, the manuscript.

## Lead contact

Requests for further information and resources should be directed to and will be fulfilled by the lead contact, Pedro L. Herrera.

## Declaration of generative AI and AI-assisted technologies in the writing process

During the preparation of this work, the authors used ChatGPT (OpenAI) and Claude (Anthropic) to assist in literature searches and improve readability and language of the manuscript. After using these tools, the authors reviewed and edited the content as needed and take full responsibility for the content of the published article.

---

**Extended Data Figure 1.**
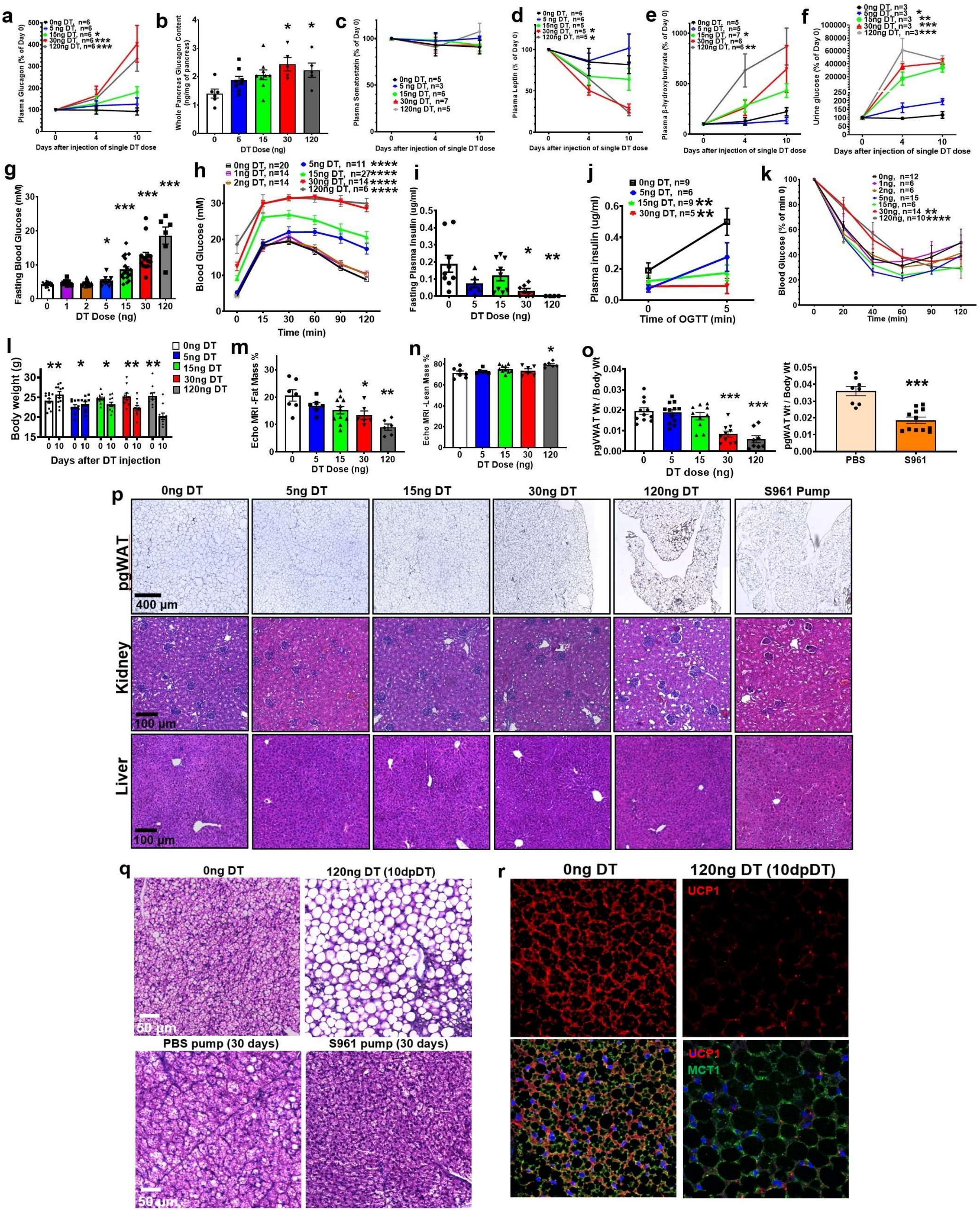
Graded β-cell ablation defines thresholds for systemic metabolic phenotypes. Two-month-old male *RIP-DTR* mice received a single i.p. injection of DT and were analysed at 10 dpDT, or longitudinally where indicated. 5, 15, 30, and 120 ng of DT correspond to ∼50%, ∼85%, ∼95%, and ∼99% β-cell ablation, respectively. **a,** Plasma glucagon. **b,** Whole-pancreatic glucagon content. **c,** Plasma somatostatin. **d,** Plasma leptin. **e,** Plasma β-hydroxybutyrate. **f,** Urine glucose. **g,** Fasting blood glucose (16 hr fast) prior to oral glucose tolerance test (OGTT). **h,** OGTT. **i,** Fasting plasma insulin (16 hr fast) prior to OGTT. **j,** Plasma insulin 5 min after oral glucose challenge during OGTT. **k,** Insulin tolerance test (ITT). **l,** Body weight at 0 dpDT and 10 dpDT. **m,** EchoMRI fat mass. **n,** EchoMRI lean mass. **o,** Perigonadal WAT (pgWAT) weight normalized to body weight after β-cell ablation or S961 treatment. **p,** Representative H&E staining of perigonadal WAT, kidney and liver (n=3-4). **q,** Representative H&E staining of iBAT 10 days after 120 DT or 30 days after S961 treatment (n=3). **r,** Representative UCP1 and MCT1 immunofluorescence of iBAT at 10 dpDT. All measurements were performed in the non-fasting state, except for measurements during the OGTT and ITT in g-k. Bar graphs were analysed by one-way ANOVA with Dunnett’s T3 multiple-comparisons test versus the 0 ng DT control, except for paired measurement in panel **l**, which were analysed by Wilcoxon matched-pairs signed rank test. Time-course graphs are normalized to day 0 values and analysed by two-way ANOVA versus 0 ng DT control; stars denote significant time x treatment interaction; no multiple-testing correction was applied for these targeted comparisons. Data are mean ± s.e.m. * *P* <0.05, ** *P* <0.01, *** *P* <0.001, **** *P* <0.0001. Accompanies Figure 1.

**Extended Data Figure 2.**
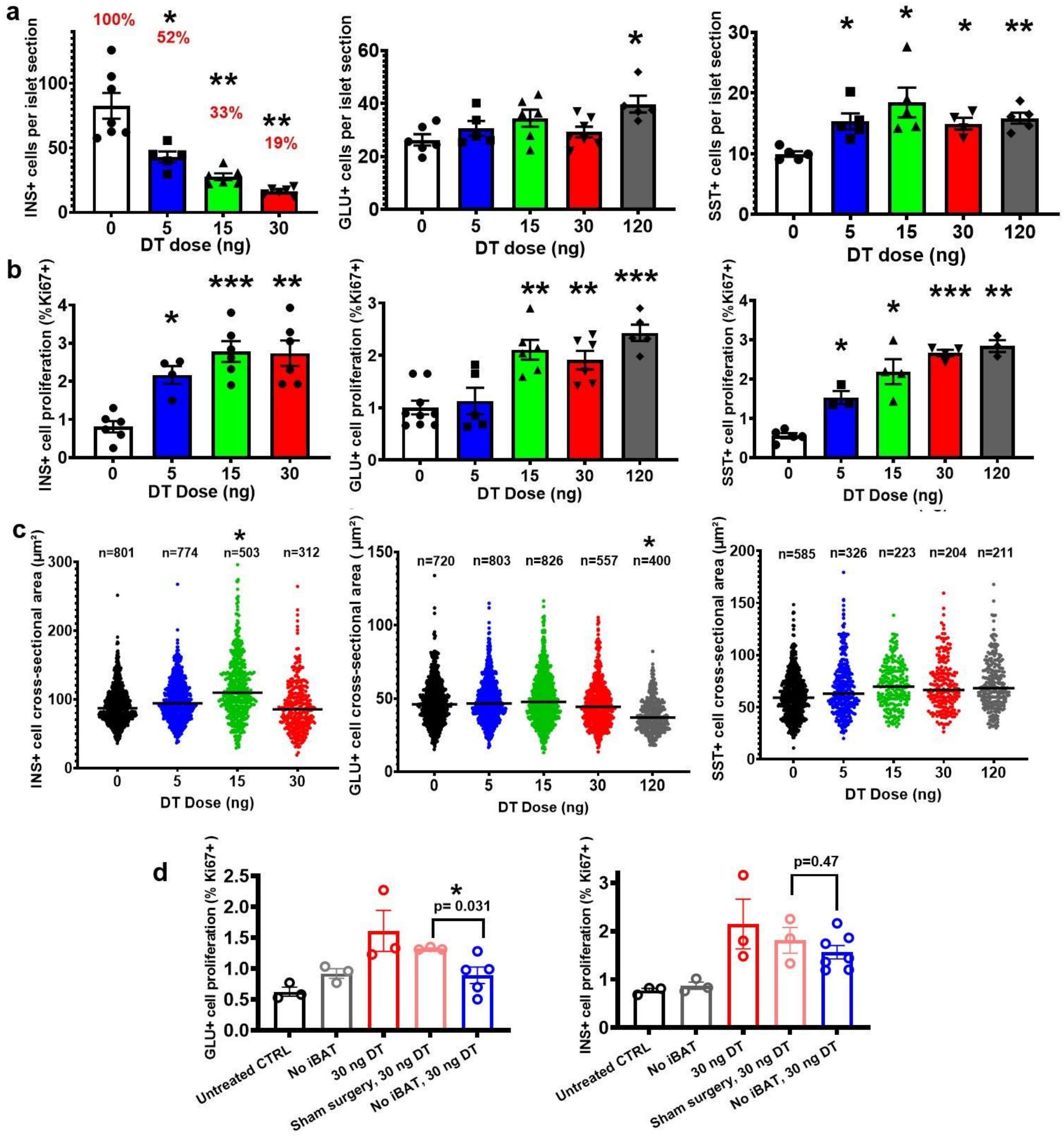
Islet endocrine cell dynamics across the spectrum of β-cell deficit. Histological analysis of islet endocrine populations at 10 dpDT. **a,** Number of hormone-positive cells per islet section; each data point represents the mean of all islets from one mouse. **b,** Percentage of hormone-positive cells that are KI67+; each data point represents one mouse. **c,** Endocrine cell cross-sectional area; each data point represents a single cell. Cells were pooled from 3-5 mice per condition; *n* indicates the total number of cells per condition. **d,** Two-month-old mice underwent surgical iBAT removal; one week later they received an injection of 30 ng DT, and Ki67+ cells were quantified at 7 dpDT. All measurements were performed in the non-fasting state. Panels **a**-**c** were analysed by one-way ANOVA with Dunnett’s T3 multiple-comparisons test versus the 0 ng DT control; statistics in panel **c** were performed on per-mouse medians. For panel **d**, the primary planned comparison was sham surgery + 30 ng DT versus iBAT removal + 30 ng DT (Welch’s two-sided t-test); Mann–Whitney testing yielded consistent results. Data are mean ± s.e.m. * *P* <0.05, ** *P* <0.01, *** *P* <0.001. Accompanies Figure 1.

**Extended Data Figure 3.**
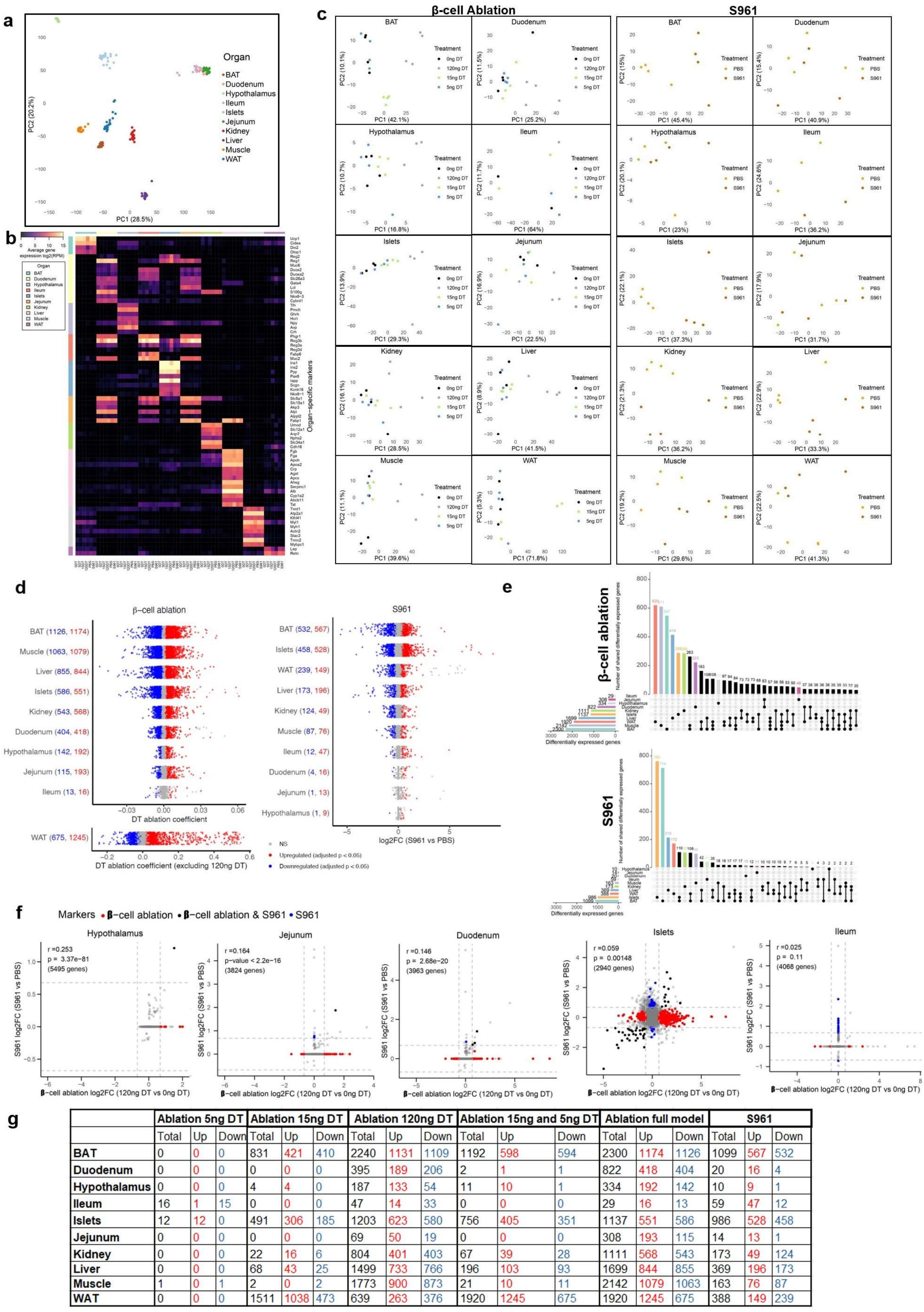
Severe β-cell ablation and S961 treatment induce tissue-specific global transcriptional changes in peripheral organs. 5, 15, and 120 ng of DT correspond to ∼50%, ∼85%, and ∼99% β-cell ablation, respectively. Bulk RNA-seq was performed on ten peripheral organs ten days after treatment, using the same mouse cohort as for the plasma multiomics. **a,** PCA plot of all tissues and all experimental conditions. **b,** Expression of organ-specific marker genes. Markers were selected based on GTEx portal data and manually curated from the literature. The heatmap shows mean gene expression, log2(RPM), for each treatment group. **c,** PCA plots for individual organs, shown separately for β-cell ablation and S961 treatment groups. **d,** Differential gene expression from bulk RNA-seq across organs For β-cell ablation, the x-axis shows the treatment coefficient from the model including all ablation levels as a continuous variable (with a separate panel for WAT as the 120 ng DT group was excluded, see Methods). For S961, the x-axis shows the log2 fold-change relative to control. Significantly altered genes are highlighted (adjusted *P* < 0.05). **e,** UpSet plot of differentially expressed genes following β-cell ablation (top) or S961 treatment (bottom) in each tissue. Bars and counts corresponding to tissue-specific differentially expressed genes are colored by tissue. Intersections of less than 30 genes (ablation) or 2 genes (S961) were removed. **f,** As in Figure 3e, for the remaining five organs. **g,** Summary of differentially expressed genes (adjusted *P* < 0.05) per tissue for each model. Total differentially expressed genes are shown in black, upregulated genes in red, and downregulated genes in blue. Accompanies Figure 3.

**Extended Data Figure 4.**
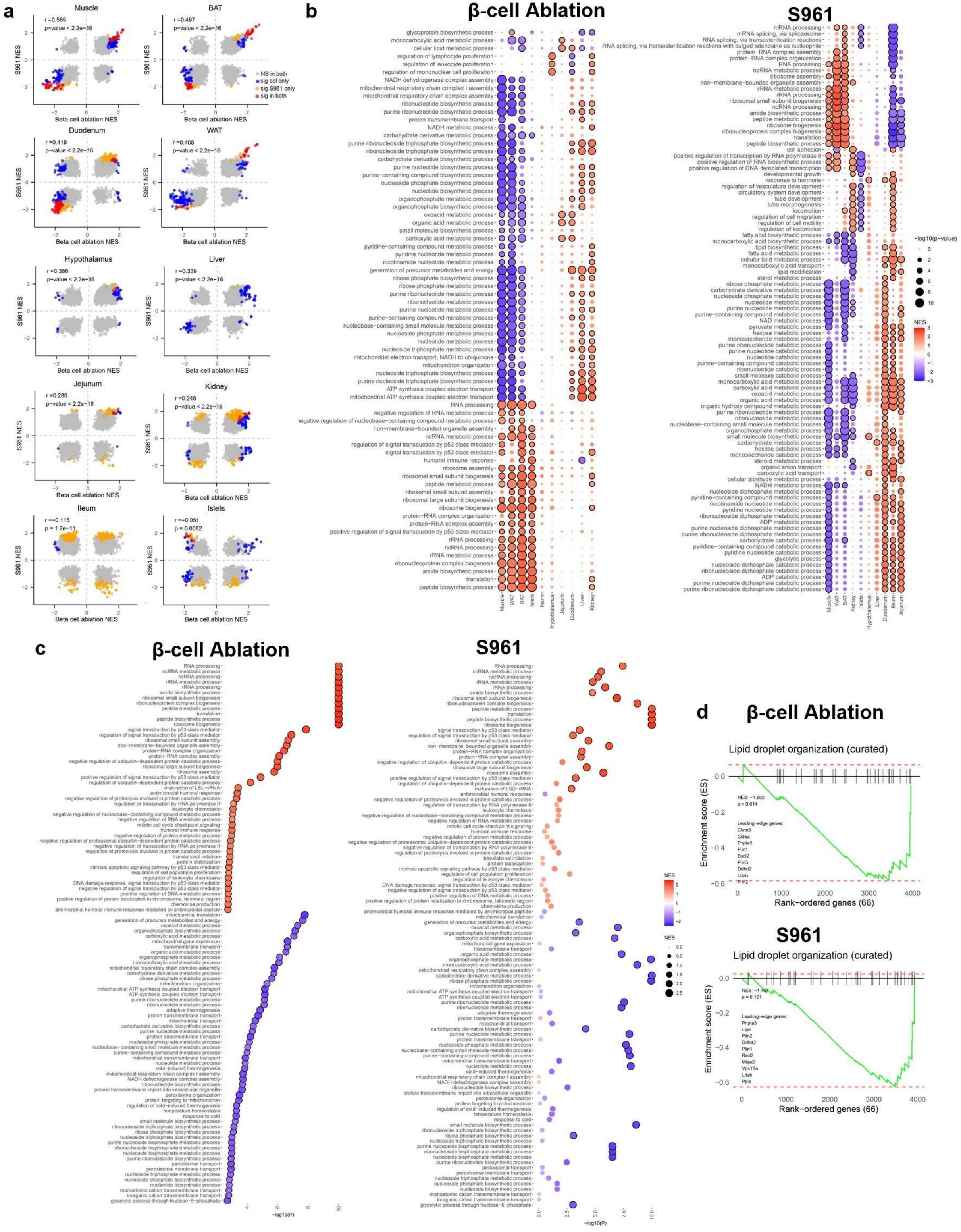
Biological processes affected by β-cell ablation and S961 treatment across ten organs. a, Comparison of GSEA results between β-cell ablation and S961 experiments for all mouse GO Biological Processes. Axes show NES for each experiment; each dot corresponds to a pathway. Colors indicate whether the enrichment is significant in the β-cell ablation experiment, the S961 experiment, or both. **b,** Significantly enriched GO Biological Processes identified by GSEA following β-cell ablation and S961 treatment across ten organs. Processes with a significant enrichment (adjusted *P* < 0.05) in at least three organs are shown; processes already shown in Figure 3a-b are excluded. A black outline indicates significance. **c,** Significantly enriched GO Biological Processes (adjusted *P* < 0.05) in BAT following β-cell ablation or S961 treatment. Processes already shown in Figure 3a-b are excluded. **d,** GSEA enrichment plots showing the running enrichment score (ES) for the curated lipid droplet organisation gene set (see methods) across the rank-ordered gene list. Accompanies Figure 3.

**Extended Data Figure 5.**
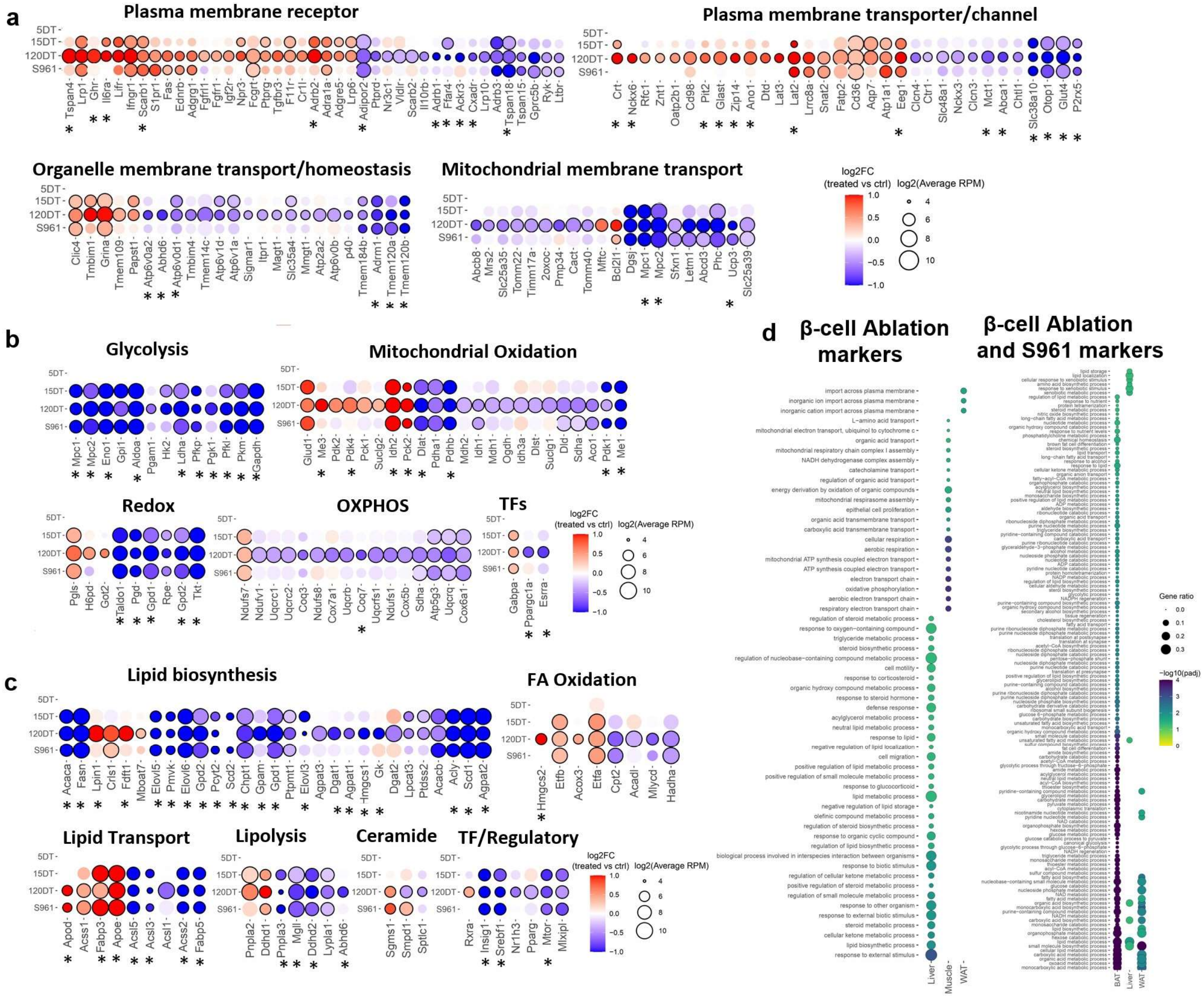
β-cell ablation and S961 treatment affect BAT transmembrane protein, glucose homeostasis and lipid metabolism gene expression. 5, 15, and 120 ng of DT correspond to ∼50%, ∼85%, and ∼99% β-cell ablation, respectively. **a-c**, Differential expression of BAT genes ten days after treatment, corresponding to curated gene sets (see methods) encompassing transmembrane proteins (**a**), enzymes and regulators of glucose homeostasis (**b**), and lipid metabolism (**c**). A black outline indicates a significant result (adjusted *P* < 0.05). Stars indicate genes that are BAT β-cell ablation-specific or shared β-cell ablation and S961 markers from Figure 3e. **d,** GO Biological Processes enriched among β-cell ablation-specific or shared β-cell ablation/S961 markers from Figure 3e in BAT, liver, muscle, and WAT, identified by pathway over-representation analysis (ORA). GO terms with adjusted *P* < 0.05 in at least one organ and at least five overlapping genes between markers and annotated genes were retained. Dot size represents the GeneRatio (number of overlapping genes divided by the number of successfully mapped markers). Accompanies Figure 3.

**Extended Data Figure 6.**
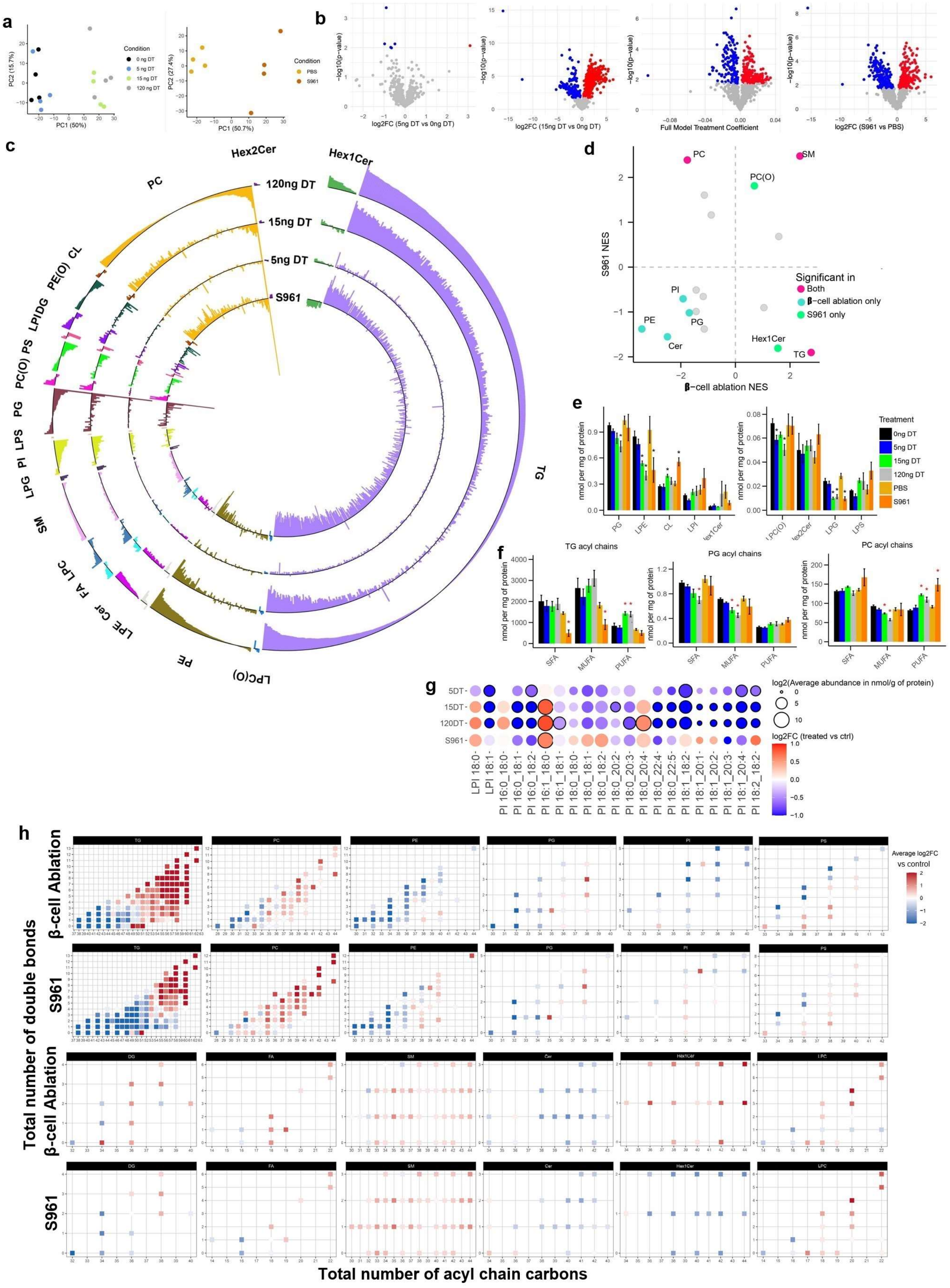
Targeted lipidomics of BAT ten days after β-cell ablation and S961 treatment. The same mouse cohort used for plasma multiomics and organ bulk RNA-seq was used for BAT lipidomics. 5, 15, and 120 ng of DT correspond to ∼50%, ∼85%, and ∼99% β-cell ablation, respectively. **a,** PCA of BAT lipidomics after β-cell ablation or S961 treatment. **b,** Volcano plots showing differential abundance of BAT lipids. The x-axis shows either the log2 fold-change in the 5 ng DT, 15 ng DT, or S961-treated groups relative to their respective controls, or the treatment coefficient from the full model with a continuous treatment variable including all ablation levels. Lipids with adjusted *P* < 0.05 are highlighted. **c,** Circos plot of all quantified BAT lipids. Tracks show differential lipid abundance for each treatment group relative to the corresponding control, expressed as log2FC. **d,** BAT lipid classes enriched or depleted following β-cell ablation and S961 treatment, identified by GSEA. Labeled points correspond to lipid classes significantly enriched or depleted (adjusted *P* < 0.05) in at least one treatment. **e,** Total abundance (nanomoles per gram of protein) of quantified lipid classes in BAT across treatment groups, calculated as the sum of abundances of all quantified lipids within each class. Data are mean ± s.e.m.; n= 4 per group. *Unadjusted *P* < 0.05 from linear modeling of the log-transformed total abundance per lipid class as function of treatment group. **f,** Abundance of acyl chains in TG, PG, PC lipids grouped by degree of unsaturation: saturated fatty acyls (SFA), monounsaturated fatty acyls (MUFA), and polyunsaturated fatty acyls (PUFA). Data are mean ± s.e.m.; n= 4 per group. Significance was determined by one-way ANOVA with Dunnett’s T3 multiple-comparisons test versus controls. **g,** Differential abundance of PI and LPI species containing 18-carbon acyl chains. A black outline indicates a significant result (adjusted *P* < 0.05). **h,** Differential abundance of lipids grouped by lipid class, total acyl carbon number, and total number of acyl double bonds. Color represents the log2 fold-change in the 120 ng DT or S961-treated groups relative to respective controls. Accompanies Figure 4.

**Extended Data Figure 7.**
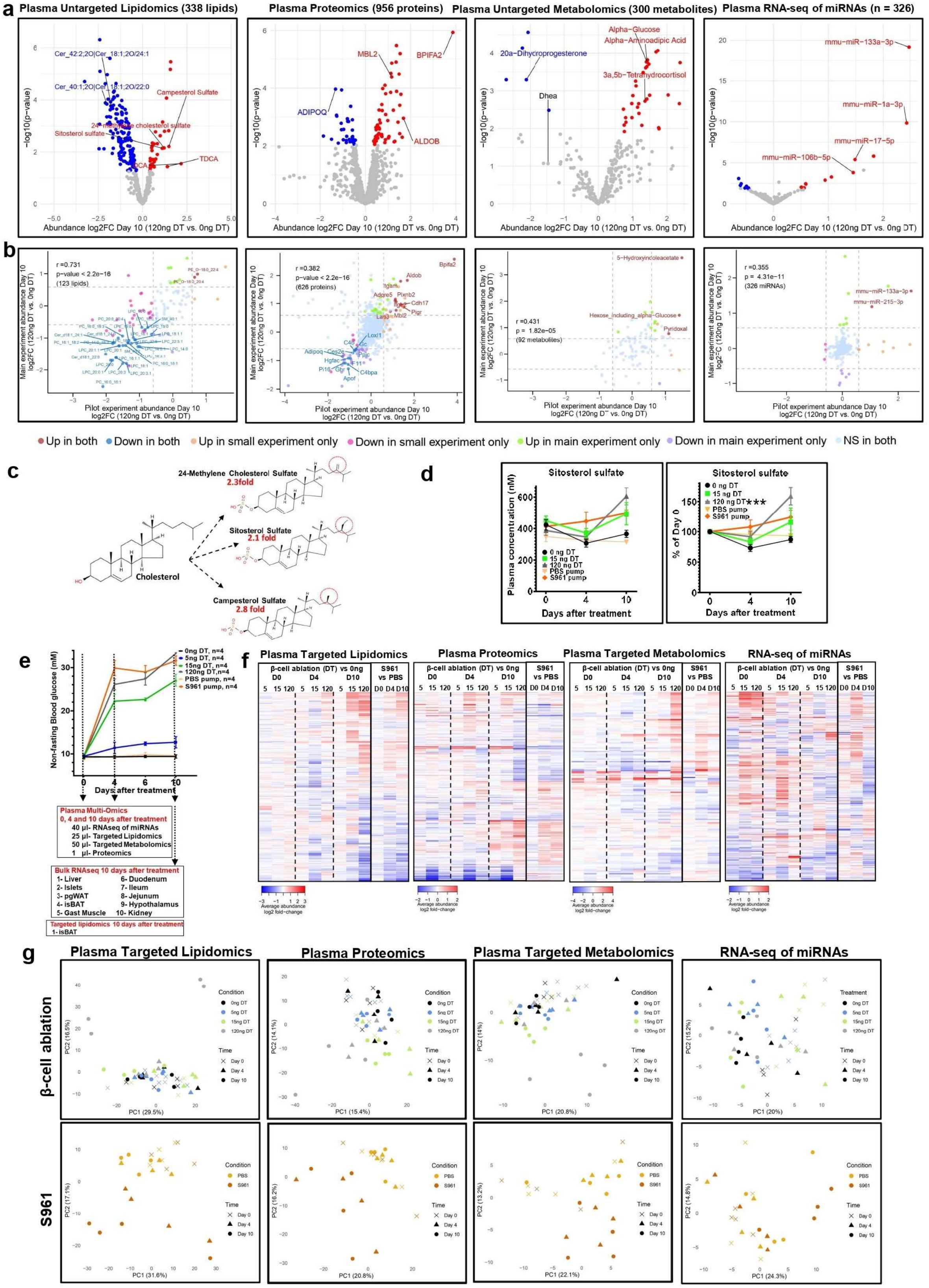
Plasma multiomics profiling reveals coordinated diabetes-associated molecular changes following severe β-cell ablation. 5, 15, and 120 ng of DT correspond to ∼50%, ∼85%, and ∼99% β-cell ablation, respectively. **a-c,** Results from the pilot plasma multiomics experiment comparing mice treated with 120 ng DT versus non-ablated controls at 10 dpDT (n=3-4 per group). **a,** Volcano plots showing differential abundance of plasma molecules. Significant molecules (adjusted *P* < 0.1) are highlighted. **b,** Correlation of log2 fold-changes observed in the pilot experiment with those obtained in the main graded β-cell ablation experiment. Molecules with adjusted *P* < 0.1 and at least a 1.5-fold change in either direction (i.e. ǀlog2FC ǀ **≥** 0.585) in either or both experiments are colored according to the legend. **c,** Structural relationship between cholesterol and three sulfated phytosterols —campesterol sulfate (ST 28:1;O;S), sitosterol sulfate (ST 28:2;O;S), and 24-methylene cholesterol sulfate (ST 29:1;O;S)— identified as significantly increased in plasma following severe β-cell ablation. Fold-changes relative to controls are indicated. **d,** Plasma sitosterol sulfate concentrations (left) and values normalized to day 0 (right), measured by targeted lipidomics at days 4 and 10 following β-cell ablation (15 ng or 120 ng DT) or S961 treatment, in an independent cohort (same cohort as Extended Data Figure 10c; n=5 per condition). Data are mean ± s.e.m.; Statistical significance of two-way ANOVA versus the corresponding control is indicated (time x treatment interaction); no multiple-testing correction was applied for these targeted comparisons. \*\*\**P* < 0.001. **e,** Experimental timeline of the main plasma quadri-omics experiment showing graded β-cell ablation or S961 treatment. Plasma sampling at days 0, 4 and 10, bulk RNA-seq of ten peripheral organs and targeted BAT lipidomics at day 10, all from the same mouse cohort. Non-fasting blood glucose trajectories are shown for each treatment group (mean ± s.e.m). **f,** Heatmaps comparing plasma abundance versus the corresponding control at days 0, 4 and 10 after treatment across omics layers and experimental groups. Pre-treatment (day 0) differences were minimal for lipids, proteins, and metabolites; greater variability between samples was observed at day 0 for miRNAs. **g,** PCA across plasma omics layers. Accompanies Figure 5.

**Extended Data Figure 8.**
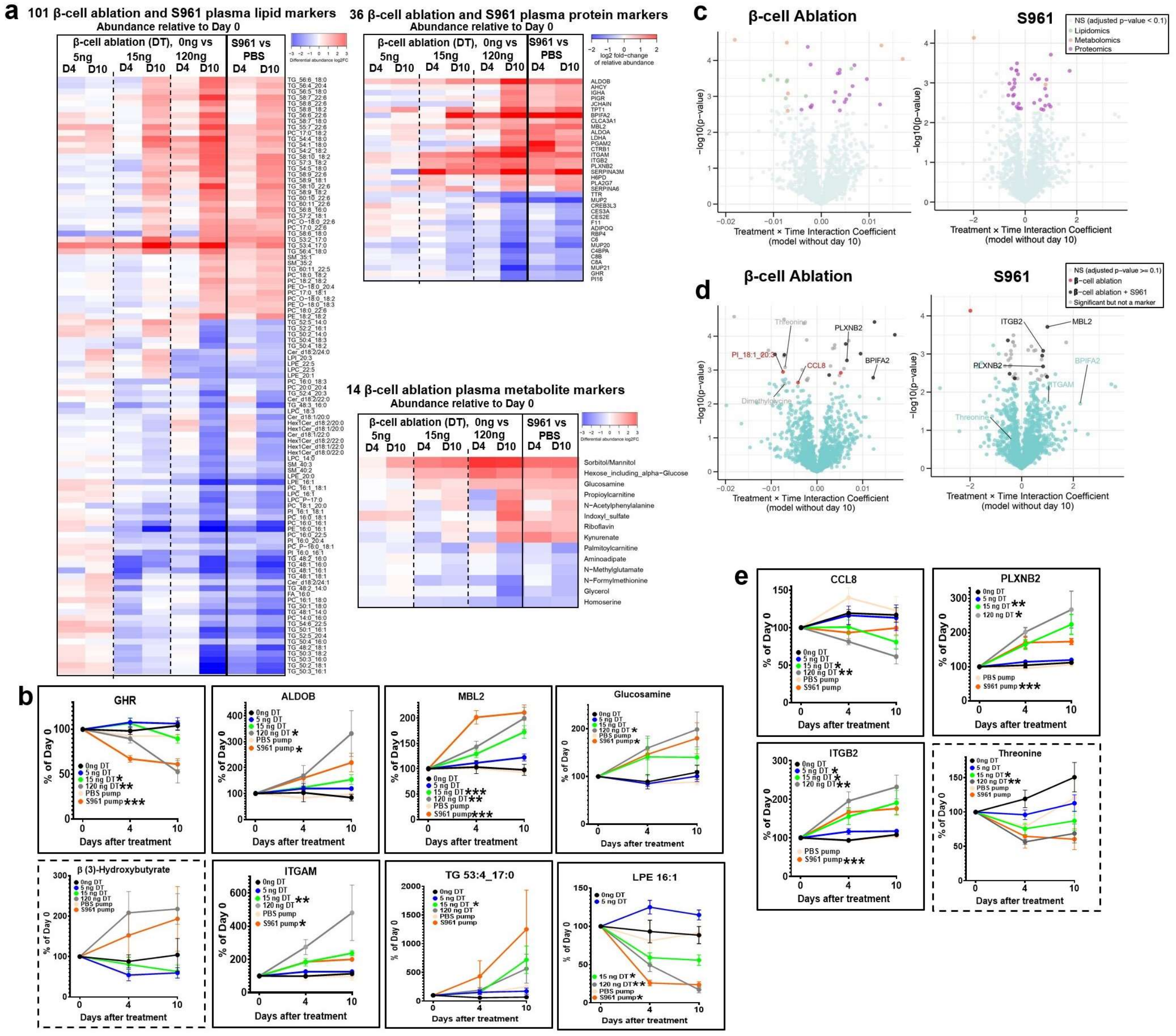
Plasma markers shared between β-cell ablation and S961 treatment, and showing significant differences 4 days after treatments. 5, 15, and 120 ng of DT correspond to ∼50%, ∼85%, and ∼99% β-cell ablation, respectively. **a,** Heatmaps showing abundance changes of β-cell ablation plasma markers, expressed as log2-transformed FC/FC. FC/FC calculations as described in Figure 5b. **b,** Time-course trajectories of selected shared β-cell ablation and S961 plasma markers, plus the diabetic ketoacidosis marker ketone β-hydroxybutyrate for comparison **c,** Volcano plots showing treatment × time interaction coefficients and statistical significance from linear mixed-effects models applied to plasma lipids, metabolites, and proteins after graded β -cell ablation or S961 treatment, using day 0 and 4 data only. Each dot represents an individual molecular feature; those with adjusted *P* <0.1 are colored by omics class. **d,** Same data points as in (**c**), with coloring indicating marker status. **e,** Time-course trajectories of selected molecules from (d). Data are normalized to Day 0 values and shown as mean ± s.e.m. (n= 4 per group). Statistical significance of two-way ANOVA versus the corresponding control is indicated (time x treatment interaction); no multiple-testing correction was applied for these targeted comparisons. \**P* < 0.05, \*\**P* < 0.01, \*\*\**P* < 0.001. A dashed outline indicates a feature that did not meet the criteria for marker inclusion but was included for comparison. Accompanies Figure 5.

**Extended Data Figure 9.**
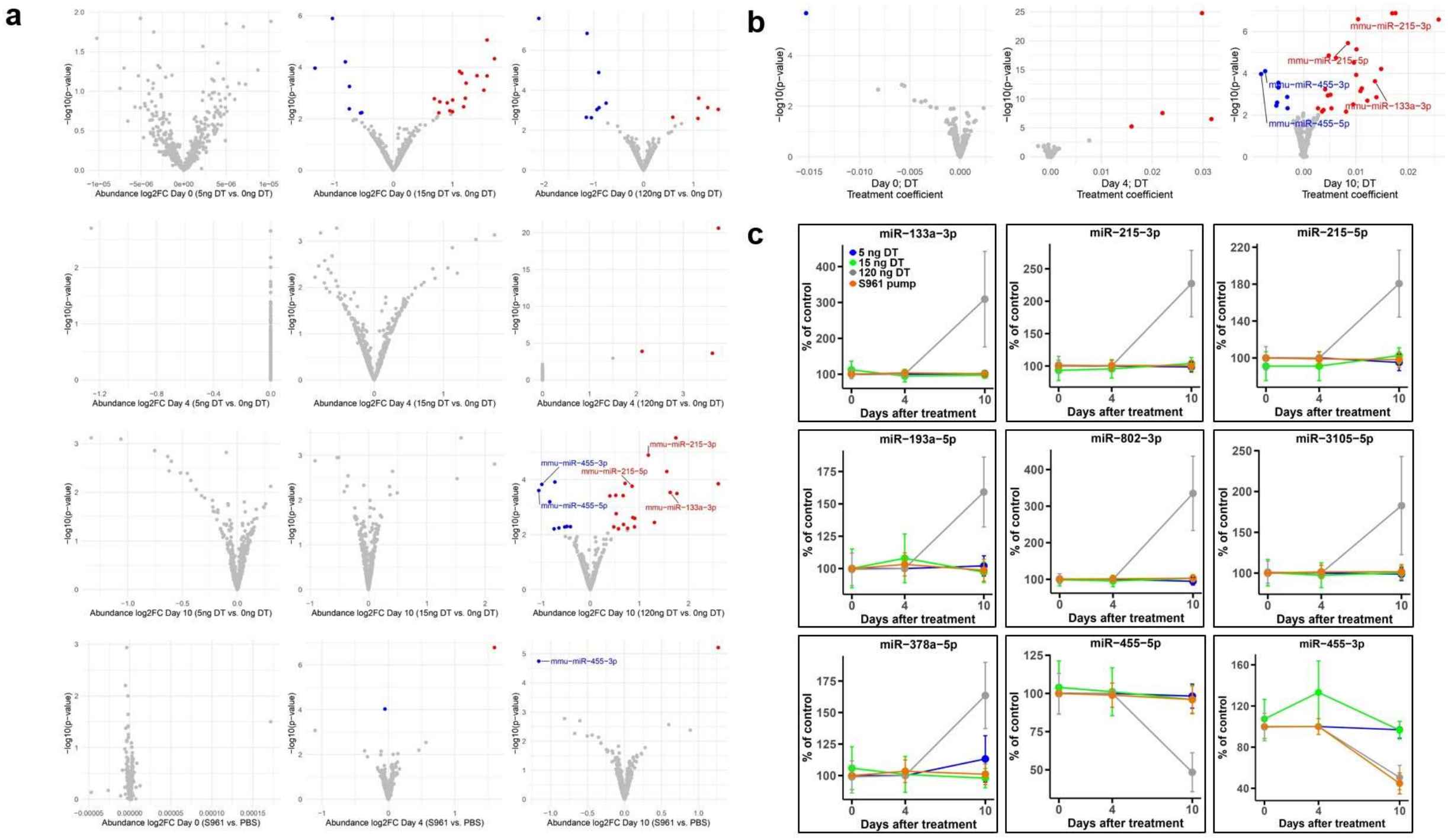
β-cell ablation-specific plasma miRNAs. 5, 15, and 120 ng of DT correspond to ∼50%, ∼85%, and ∼99% β-cell ablation, respectively. **a,** Volcano plots showing differential plasma miRNA abundance for each treatment group relative to the corresponding control at days 0, 4, and 10 after β-cell ablation (top, each ablation level plotted individually) or S961 treatment (bottom). Features with adjusted *P* < 0.1 are colored. **b,** Volcano plots showing treatment coefficients and statistical significance (−log10 *P* values) at days 0, 4, and 10 after β-cell ablation. The model includes data from all three ablation levels plus controls, with DT dose as a continuous response variable. **c,** Time-course trajectories of selected β-cell ablation-specific miRNA plasma markers and one shared β-cell ablation and S961 marker (miR-455-3p) across treatment groups. Data are not normalized to baseline (Day 0) values, but instead normalized to the respective control value for each day and shown as mean ± standard error of the FC estimate (n= 4 per group). Accompanies Figure 5.

**Extended Data Figure 10.**
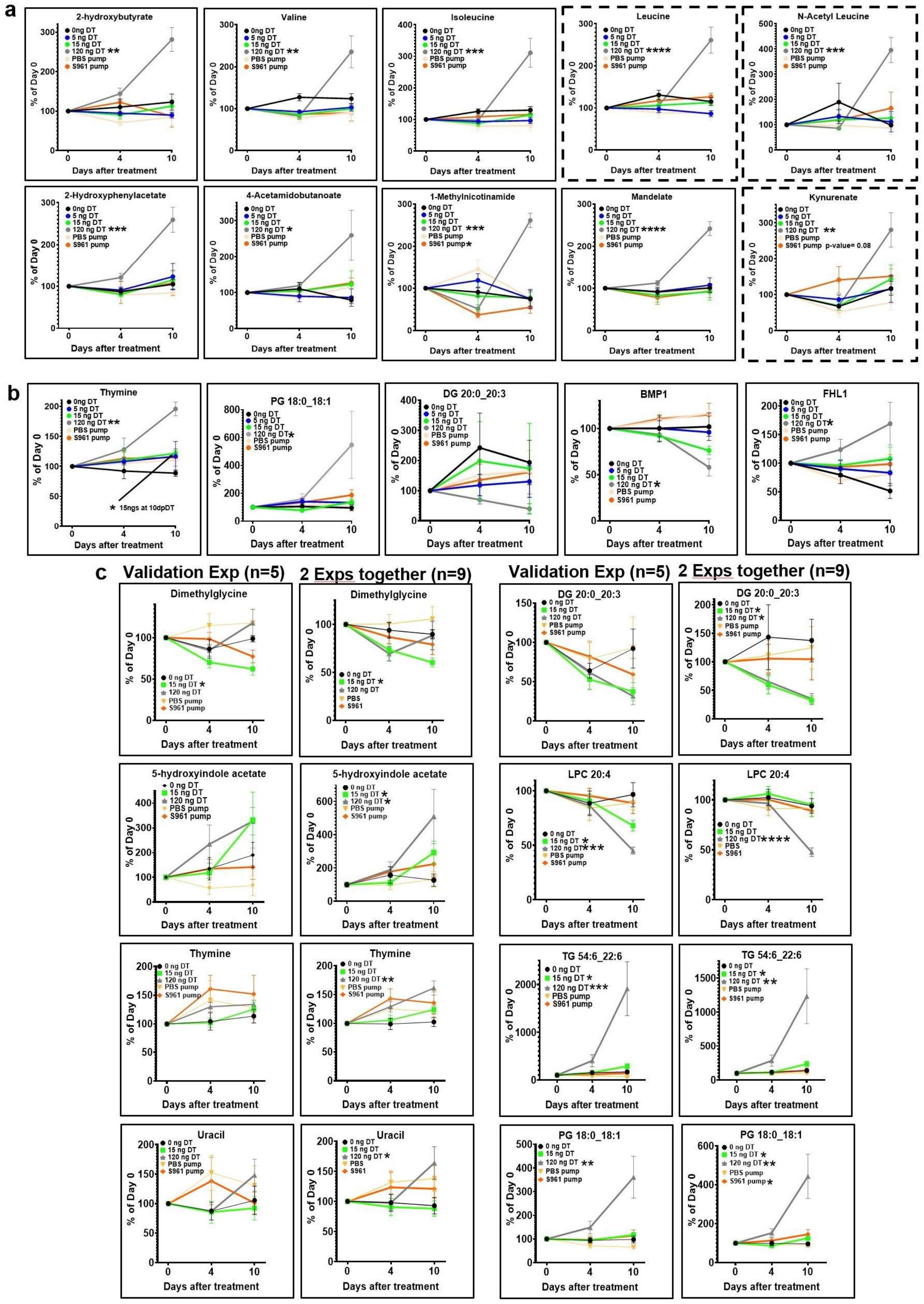
Validation and temporal dynamics of selected β-cell ablation plasma markers. 5, 15, and 120 ng of DT correspond to ∼50%, ∼85%, and ∼99% β-cell ablation, respectively. **a,** Time-course trajectories of selected plasma metabolites showing strong enrichment with 120 ng DT treatment. A dashed line indicates metabolites that did not meet the criteria for β-cell ablation marker inclusion. **b,** Time-course trajectories of representative β-cell ablation plasma markers showing graded changes across ablation levels, including metabolites(thymine), lipids (PG 18:0_18:1, DG 20:0_20:3), and proteins (BMP1, FHL1). **c,** Independent validation using new cohorts (n= 5 per condition; 5ng DT condition not included), and values combined with the main plasma multiomics experiment (n= 9), for selected metabolites and lipids: dimethylglycine, 5-hydroxyindole acetate, DG 20:0_20:3, LPC 20:4, thymine, uracil, TG 54:6_22:6, and PG 18:0_18:1. Data are normalized to day 0 values and shown as mean ± s.e.m. Statistical significance of two-way ANOVA versus the corresponding control is indicated (time x treatment interaction); no multiple-testing correction was applied for these targeted comparisons. \**P* < 0.05, \*\**P* < 0.01, \*\*\**P* < 0.001. Accompanies Figure 5.

**Extended Data Figure 11.**
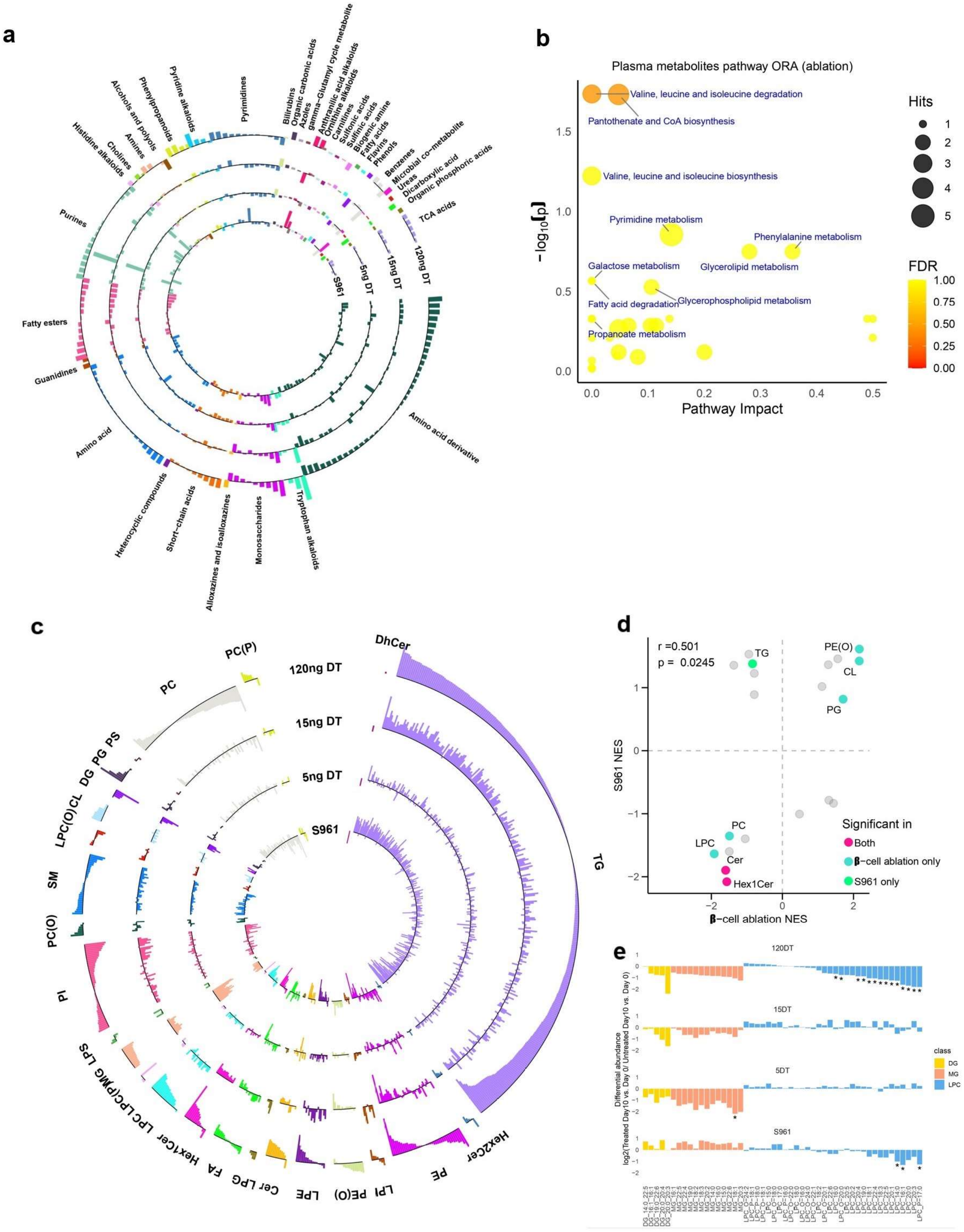
Changes in plasma metabolites and lipids in response to β-cell ablation and S961 treatment. Validation and temporal dynamics of selected β-cell ablation plasma markers. 5, 15, and 120 ng of DT correspond to ∼50%, ∼85%, and ∼99% β-cell ablation, respectively**. a,** Circos plot of all plasma targeted metabolomics results. Tracks show differential metabolite abundance for each treatment group relative to the corresponding control. The y-axis represents the log2-transformed ratio of fold changes (FC/FC) in abundance between each treatment group and its corresponding control, i.e. [treatment day 10 / treatment day 0] divided by [control day 10 / control day 0]. Colors and labels indicate metabolite classes. **b,** Metabolite over-representation analysis (ORA) performed using Metaboanalyst 6.0, using the hypergeometric test with pathways from the KEGG database and the complete set of targeted metabolites as the background list. **c,** Circos plot of all plasma targeted lipidomics results. Tracks show differential lipid abundance for each treatment group relative to the corresponding control. The y-axis represents the log2-transformed ratio of fold changes (FC/FC) in abundance, calculated as [treatment day 10 / treatment day 0] divided by [control day 10 / control day 0]. Colors and labels indicate lipid classes. **d,** Plasma lipid classes enriched or depleted following β-cell ablation and S961 treatment, identified using GSEA. The x-axis represents the GSEA normalized enrichment score (NES) for the β-cell ablation experiment; the y-axis represents that of the S961 experiment. Labeled points correspond to lipid classes that are significantly enriched or depleted (adjusted *P* < 0.05) in at least one of the two experiments. Color indicates significance category, as described in the legend. **e,** Same data as in (**a**) restricted to MG, DG, and LPC classes. Accompanies Figure 5.

**Extended Data Figure 12.**
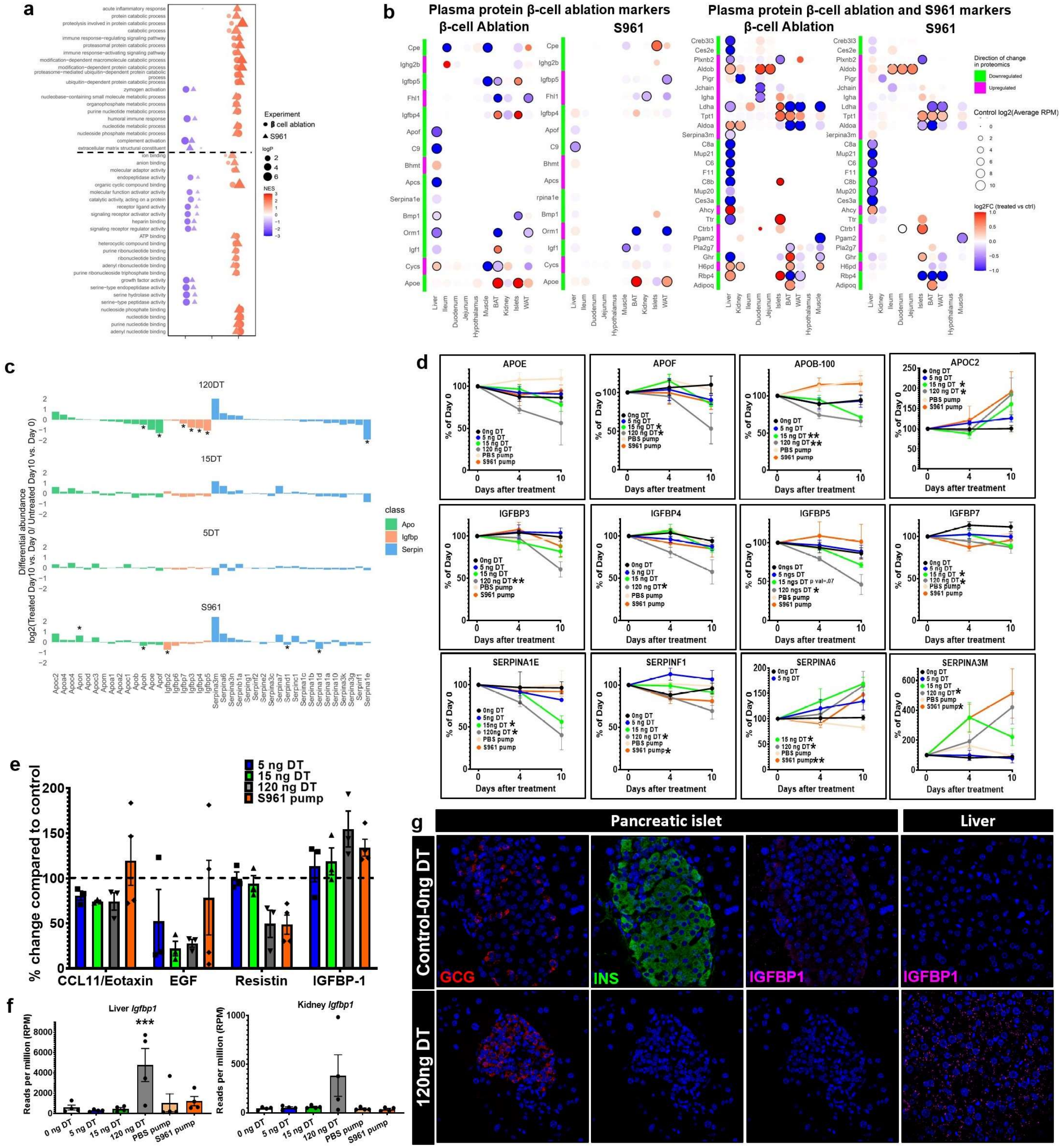
Plasma protein families show distinct dynamics following β-cell ablation and S961 treatment. Validation and temporal dynamics of selected β-cell ablation plasma markers. 5, 15, and 120 ng of DT correspond to ∼50%, ∼85%, and ∼99% β-cell ablation, respectively. **a,** GSEA analysis of plasma proteomics results ten days after β-cell ablation and S961 treatment. Results are shown for terms with at least one significant enrichment (|NES| >= 1.75 for GO biological processes, |NES| >= 1.5 for GO molecular functions, and adjusted *P* < 0.05 ) in at least one experiment. **b,** Expression of genes corresponding to plasma protein markers (Fig. 5c and Extended Data Fig. 8a) across ten organs, ten days after 120ng DT or S961 treatment, relative to respective controls. A black outline indicates a significant result (adjusted *P* < 0.05) in differential gene expression analysis. Magenta or green color bars indicate the direction of change in plasma protein abundance. **c,** Differential plasma abundance of proteins in the Apo, Igfbp and Serpin families. The y-axis represents the log2-transformed ratio of fold changes (FC/FC) between each treatment group and its corresponding control. FC/FC was calculated as (day 10 / day 0 of treated group) divided by (day 10 / day 0 of controls). **d,** Representative time-course trajectories of selected proteins from panel **c** across treatment groups. Data are normalized to day 0 values and shown as mean ± s.e.m. (n= 4 per group). Statistical significance of two-way ANOVA versus corresponding control is indicated (time x treatment interaction); no multiple-testing correction was applied for these targeted comparisons. \**P* < 0.05, \*\**P* < 0.01, \*\*\**P* < 0.001. **e,** Selected results from cytokine proteomics array (see methods) using plasma of mice from a separate cohort at 10 days after treatments. **f,** Expression in reads per million (RPM) of *Igfbp1* in liver and kidney ten days after treatment. Mean ± s.e.m. is shown; significance was determined by differential gene expression analysis using DESeq2 (adjusted *P* < 0.05). **g,** Immunofluorescence of IGFBP1 in pancreatic islets and liver of mice treated with 120 ng DT at 10 dpDT. Accompanies Figure 5.

## Methods

### RIP-DTR mice

Diphtheria toxin (D0564, Sigma, resuspended in 0.9% NaCl) was administered by a single intraperitoneal injection into 2-month-old male mice on a mixed genetic background. All experiments of this study were performed using male mice housed at 21-22°C under normal chow. In all experiments corresponding controls were always littermates and when comparing ablation with S961 all mice came from the same breeding cages. To analyse whole pancreatic insulin content, we injected 1,2,5,10,15,20, 30, 60, 90 and 120 ng DT per mouse. In all subsequent experiments, doses of 5, 15, 30 and 120 ng DT per mouse were used. Dose was not adjusted by weight but all mice were on average between 25-28 grams (Extended Data Fig. 1l). Hyperglycemic mice were monitored 2-3 times per week and euthanized after any sign of significant illness or body weight loss.

### S961 and STZ-treated mice

RIP-DTR male mice without any DT treatment were used for treatment with S961 or STZ. S961 (Novo Nordisk) was resuspended in PBS and administered in osmotic pumps (Alzet model 2002) at 5 nmol per day. Mice were put under anesthesia and pumps were implanted subcutaneously on the lower dorsal side as far away as possible from the interscapular area. For controls, PBS-only pumps were used. For treatment of S961 for 30 days, pumps were replaced every 10 days. For STZ (Sigma S0130), a single dose of 125, 150 or 175 mg/kg was injected intraperitoneally.

### Oral glucose tolerance tests and insulin tolerance tests

For OGTTs mice were fasted for 16 h and gavaged with 8% glucose in H20 adjusted by their body weight (10 μL/g). Blood samples were collected at 0 and 5 minutes after glucose challenge by submandibular bleeding using heparin coated tubes (Sarstedt 201309). For insulin tolerance tests mice were fasted for 6 hours before starting experiments and injected intraperitoneally with insulin (0.8 U/kg, Actrapid, Novo Nordisk).

### Whole pancreatic insulin and glucagon content

Whole pancreas was collected ten days after β-cell ablation, without fasting, and put in 5 mL of cold acid-ethanol solution (1.5% HCl in 70% EtOH). After overnight incubation at -20°C and it was homogenized the next day using a polytron. After another overnight incubation at -20° and centrifugation at 2000rpm, 4°C for 15 mins the supernatant was stored at -80 °C. Before analysis 1M Tris pH 7.5 was used to neutralize the acid-ethanol solution. Insulin and glucagon ELISAS (Mercodia 10-1247-01 ,10-1281-01) were used to measure concentration of solutions for each hormone and then weight of pancreas was used to calculate total content per mg of pancreas.

### ELISA analysis of plasma hormones

Blood samples were collected at days 0, 4 and 10 after ablation without fasting by submandibular bleeding using heparin coated tubes (Sarstedt 201309), centrifuged at 2000g, 4°C for 15 mins, plasma was collected and stored at -80°C. ELISAs were used to measure plasma insulin (Mercodia 10-1249-01), leptin (Millipore EZML-82K), glucagon (Mercodia 10-1281-01), and somatostatin (Phoenix pharmaceuticals EK-060-03).

### Peripheral organ 2DG uptake

Male RIP-DTR mice were injected with 15 ng DT at 2 months of age, then monitored until they segregated into mice that recover spontaneously (without any therapy) from severe hyperglycemia (>25 mM for several days) and mice that present sustained hyperglycemia. After 90 days, following a 2 hour fast, in vivo tissue-specific insulin-stimulated glucose uptake was assessed by intravenous bolus administration of 20 μCi 2-deoxy-[1,2-³H]-glucose (ARC, St. Louis, MO) i.v. in the presence of insulin (NovoRapid®) at 0.5 IU/kg i.p. Levels of [1,2-³H] deoxyglucose-6-phosphate in deproteinized blood and tissues were quantified to calculate the tissue glucose utilization index.

### Immunofluorescence analyses

Organs were fixed in 4% paraformaldehyde overnight at 4°C, embedded in paraffin and sections were cut at 5 μm thickness. Primary antibodies used were: guinea pig anti-insulin (1:400; DAKO,A0564), rabbit anti-insulin (1:1000, Molecular Probes, 701265) , mouse anti-glucagon (G2654, 1:500, Sigma), goat anti-glucagon (No dilution, Santa Cruz, sc-7779), rabbit anti-somatostatin (1:200; DAKO, A0566), rat anti-somatostatin (1:200;Merck, Mab354), mouse anti-Igfbp1 (1:100, R&D systems, AF1240 ), rabbit anti-Ki67 (1/200, Epredia, RM-9106-S1), rabbit anti-Ucp1 (1/250; abcam, ab10983), mouse anti-Mct1 (1/200, Invitrogen, MA518288), and mouse anti-β-catenin (1/100, BD biosciences, 61053) to quantify cell cross sectional area. Secondary antibodies were coupled to Alexa 488, 568,647 (1:500; Molecular Probes) or TRITC (1:500; Southern Biotech). All sections were analysed with a confocal microscope (Leica TCS SPE).

### β-cell mass quantification

Pancreata were collected without fasting and fixed overnight in 4% paraformaldehyde. Organs were embedded in paraffin and sections were cut at 5 μm thickness. 10-12 evenly spaced sections spanning the whole pancreas were cut for each mouse. Immunohistochemistry was performed for all sections using rabbit anti-insulin (1:1000, Molecular Probes, 701265). Using an in-house developed QuPath script, for all sections of each mouse DAB-positive area was measured and divided over total area of the section, this was then multiplied by pancreas weight to obtain final β-cell mass.

### Plasma quadri-omics

A pilot experiment was first performed to assess feasibility using small plasma volumes. Blood samples were collected in EDTA coated tubes (Sarstedt 201341) by submandibular bleeding, centrifuged at 2000g, 4°C for 15 min, plasma was collected and stored at -80°C. For the pilot experiment, only, 120 ng DT and 0 ng DT at 10 dpDT conditions were used following a 5 hour fast. Four independent mouse cohorts were used, one for each omics, with a sample size of n= 3-4. This pilot experiment consisted of untargeted metabolomics, untargeted lipidomics, proteomics and RNA-seq of miRNAs. For the main experiment, six experimental conditions were used: 0ng DT, 5ng DT, 15ng DT, 120ng DT, PBS pump, S961 pump, n=4 for each condition. Plasma samples were taken at three time points, day 0, 4 and 10 days after treatments following a 5 hour fast. All omics were done using the same mouse cohort, plasma samples were divided into four aliquots, one for each omics, which consisted of targeted metabolomics, targeted lipidomics, proteomics and RNA-seq of miRNAs. At day 10 the mice were euthanized and organs were collected for bulk RNA-seq and BAT lipidomics.

### Plasma RNA-seq of miRNAs

Plasma RNA was extracted from plasma samples (40 μL) using Trizol (Thermofisher, A33252) and the miRNeasy micro kit (Qiagen). RNA was eluted in 10 μL of H2O. RNA concentrations were measured using Qubit miRNA assay kit (Thermofisher, Q32880) and are available upon request. For the main plasma quadri-omics experiment, RNA was extracted from plasma samples (40 μL) in three batches corresponding to day 0, 4 and 10, and RNA was eluted in 12 μL of H2O. As expected, plasma RNA concentrations were highly variable, with some samples being under the detection limit of the Qubit kit. Therefore, miRNA sequencing libraries were built using 5 μL of eluted RNA solution regardless of concentration using QIAseq miRNA Library Kit (Qiagen 331505) and Qiaseq miRNA 12 index Kit IL UDI (Qiagen 331905). Library quality control and sequencing was performed in the Genomics facility of the University of Lausanne.

### Plasma untargeted metabolomics

Analysis was performed in the laboratory of Prof. Serge Rudaz in the University of Geneva, as previously described 1. Briefly, plasma samples (50 μL) were prepared by protein precipitation and analysed by LC-MS (maXis 3G Q-ToF). Samples were analysed by three LC-MS modes: zwitterionic HILIC (ZHI), reverse phase (RP) and amide HILIC (AHI). Samples were analysed twice in the same analytical sequence. Raw data were processed using Progenesis QI for peak picking and peak grouping. Raw data preprocessing steps were adjusted and performed by: 1) Feature filtering: Max CV of QC samples. 2) Feature filtering: Min ratio of CV of non-QC samples to CV of QC samples. 3) Feature filtering based on QC-to-dilutedQC ratios and RSD. 4) Feature drift correction by LOESS. 5) Sample normalization was done by PQN or total useful signal.

### Plasma untargeted lipidomics

Analysis was performed at the Metabolomics and Lipidomics Platform of the University of Lausanne. Plasma samples (25 μL) were extracted with 125 μL of IPA for lipid extraction (by vortexing) 2-4. Extracted samples were analysed by reversed phase liquid chromatography coupled to high resolution mass spectrometry (RPLC-HRMS) instrument (Agilent 6550 IonFunnel QTOF) 5-7. Raw LC-HRMS and MS/MS data was processed using MS-Dial software 8. Relative quantification of lipids was based on EIC (Extracted Ion Chromatogram) areas for the monitored precursor ions at the MS1 level. The obtained tables (containing peak areas of detected and identified lipids by MS and MS/MS and MS only across all samples) were exported to R software where the signal intensity drift correction was done within the LOWESS/Spline normalization program 8 followed by noise filtering (CV (QC features) > 30%) and visual inspection of linear response.

### Plasma proteomics

Analysis was performed in the proteomics platform of the EPFL in Lausanne, Switzerland, as previously described. Plasma samples (1 µL) were digested using the Filter-Aided Sample Preparation (FASP) protocol 9 with minor modifications. A mixture of each biological sample was spiked as one channel and used as bridge channel in all individual TMT sets. TMT-labelled samples were then pooled at a 1:1 ratio across all samples. Data acquisition was performed on a Dionex Ultimate 3000 RSLC nano UPLC system on-line connected with a Lumos Fusion Orbitrap Mass Spectrometer. For TMT data analysis, raw data were processed using SEQUEST, Mascot, MS Amanda 10 and MS Fragger 11 in Proteome Discoverer v.2.4 against a concatenated database consisting of the Uniprot Mus musculus Reference proteome database (55315 protein sequences Release 2022_01) and MaxQuant Contaminants. For the main plasma experiment, the β-cell ablation samples were analysed separately from the S961 samples. In the β-cell ablation samples 844 proteins were quantified while in the S961 samples 883 proteins were quantified. There were 727 proteins that were shared between treatments and that were used to identify β-cell ablation/S961 markers.

### UK Biobank plasma proteomics dataset analysis

We selected 299 proteins in the UK biobank plasma proteomics dataset based on overlap with the mouse plasma proteomics dataset (727 proteins shared between β-cell ablation and S961 experiments, see above). These 299 proteins were measured using the OLINK technology, in addition to IGF1 measured with biochemical methods and 5 metabolites (leucine, isoleucine, valine, Total BCAA and hydroxybutyrate) measured with NMR, (UK biobank codes p30770_i0, p23465_i0, p23467_i0, p23464_i0, p23466_i0, p23474_i0). We also included 21 more proteins from the UK biobank dataset that were not in the mouse dataset but were part of the cytokine array described below like IGFBP1, or were related to the mouse proteins, like other members of the Serpin family. Details of protein OLINK assays are available here: https://biobank.ndph.ox.ac.uk/ ukb/label.cgi?id=1839 and more here 12. We used specific definitions of T1D and T2D as noted in Supplementary Table 12. We performed regressed diabetes status on these biomarker levels, using age, sex and BMI at baseline as covariates. To account for multiple testing across the 321 proteins, Bonferroni correction was applied.

Plasma cytokine array analysis. Using different mouse cohorts from the main plasma quadri-omics experiment, we collected plasma ten days after treatments, after a 5hr fast. We used 150 µL of plasma for each membrane of the Proteome Profiler Mouse XL Cytokine Array (R&D systems, ARY028). For the ablation group as each kit had four membranes, we used samples from mice injected with 0, 5, 15, and 120 ng DT, and three different kits for a total n=3 per condition. For the S961 group, we used samples from PBS or S961-treated mice, two membranes for each treatment for each kit, and two different kits, for a total of n=4 per condition; in this way, each kit had two PBS control samples. For analysis, we subtracted the values of the negative control spots for each spot, and then we averaged the values for each analyte spot duplicate for each treatment in each kit and calculated the fold change over the average values of the corresponding control samples (0 ng DT or PBS pump) that we ran in each kit.

Plasma targeted metabolomics. Analysis was performed at the Metabolomics and Lipidomics Platform of the University of Lausanne. Plasma samples (20 µL) were extracted by the addition of 80 µL of methanol. Extracted samples were analysed by Hydrophilic Interaction Liquid Chromatography coupled to tandem mass spectrometry (HILIC -MS/MS) 4,13 in both positive and negative ionization modes using a 6495 triple quadrupole system (QqQ) interfaced with 1290 UHPLC system (Agilent Technologies). Raw LC-MS/MS data was processed using the Agilent Quantitative analysis software (version B.07.00, MassHunter Agilent technologies). Relative quantification of metabolites was based on EIC (Extracted Ion Chromatogram) areas for the monitored MRM transitions. Signal intensity drift correction and noise filtering (if necessary using CV (QC features) > 30%) was done within the MRM PROBS software 8 .

Plasma targeted lipidomics. Analysis was performed at the Metabolomics and Lipidomics Platform of the University of Lausanne. Plasma samples (25 µl) were extracted by the addition of 125 µL of isopropanol (IPA) 14 pre-spiked with the internal standard (IS) mixture containing 75 isotopically labeled lipid species (with multiple representatives of each lipid class with respect to varied fatty acid composition). Internal standard mixture composition: Ultimate Splash One® mixture comprising 69 internal standards was purchased from Avanti (Alabaster, AL, USA). The additional isotopically labeled standards: HCER(d18:1/15:0)d7, LCER((d18:1/15:0)d7, DCER(d18:1/13:0)d7, arachidonic acid(20:4)d8, docosahexaenoic acid (22:6)d5 and eicosapentaenoic acid(20:5)d5, were purchased from Sigma-Aldrich. For targeted quantification of sitosterol sulphate we used sitosterol sulphate (trimethylamine) as a standard (MedChemExpress HY-N10478A). Lipid plasma extracts were analysed by Hydrophilic Interaction Liquid Chromatography coupled to electrospray ionization tandem mass spectrometry (HILIC ESI -MS/MS) 14 in both positive and negative ionization modes 4 using a TSQ Altis LC-MS/MS system (Thermo Scientific) in a dual-column setup. Raw LC-MS/MS data was processed using the Trace Finder Software (version 4.1, Thermo Fisher Scientific). The lipid abundance is reported as estimated concentration using a single-point calibration with a mixture of internal standards (IS) spiked at known concentration and designed to correct for diversity in fatty acid chain length and degree of unsaturation 15.

Plasma lipidomics, proteomics and metabolomics data analysis. Lipids with concentrations <0.2 nM and metabolites with missing values in any sample were excluded. Lipid, protein and metabolite abundances were log2-transformed prior to analysis. Z-score normalization was performed for principal component analysis (PCA) only. For the pilot plasma quadri-omics experiment, differential abundance analysis was performed using the empirical Bayes moderated t-test implemented in the Limma R package. For pilot metabolomics data, technical replicates were averaged prior to statistical testing. For the main plasma quadri-omics experiment, molecules displaying differential temporal trajectories between treatment groups were identified separately for the β-cell ablation and insulin signalling inhibition experiments using linear mixed-effects models. Abundance was modelled as: ∼ c + t + c:t + (1|mouse), where c represents treatment condition, t represents time (days 0, 4 and 10), and c:t represents the interaction between treatment and time. Mouse identity was included as a random intercept to account for repeated measurements. For the β-cell ablation experiment, treatment was modelled either as a continuous variable (0, 5, 15 and 120 ng DT) or as a categorical variable, depending on the analysis. The continuous model was used as the primary approach because it increases statistical power, reduces multiple-testing burden, and identifies molecules that change progressively with increasing β-cell loss. The categorical model was used to evaluate individual treatment groups and calculate log2 fold changes relative to controls. Additional analyses were performed using modified continuous models excluding either the 120 ng DT group or day 10 samples. The model used for each analysis is indicated in the corresponding figure legends and Results sections. For the S961 experiment, treatment was modelled as a binary variable (PBS or S961). In both experimental paradigms, significance of the interaction term (c:t) was used to identify molecules with treatment-dependent temporal trajectories. Mixed-effects models were fitted using the lme4 R package (v2.0-1), and p-values were estimated using Satterthwaite’s approximation implemented in lmerTest (v3.2-1). Given the higher biological variability typically observed in plasma measurements, differentially regulated molecules were defined using an adjusted P-value <0.1.

Plasma miRNA sequencing data analysis. Raw FASTQ reads were processed using the sRNAbench pipeline (sRNAtoolbox docker image v0.0.6, ugrbioinfo/srnatoolbox). Reads were mapped against the mouse genome and miRNA reference databases using the following parameters: protocol = Q, species = GRCm39_mp, microRNA = mmu, libs = GRCm39_RNAcentral, libs = GRCm39_ncRNA, libs = GRCm39_cdna, and tRNA = GRCm39_genomic_tRNA.fa. Mapping was performed using the reference databases distributed with sRNAbench/sRNAtoolbox, including RNAcentral and Ensembl (release 104) Mus musculus GRCm39 annotations. For the pilot experiment, miRNAs with ≥10 reads in at least 2 samples were retained, and abundance was modelled as a function of the treatment group. In the main plasma experiment, variance-stabilized log-transformed counts were used for PCA, and differential expression analysis was performed with DESeq2 16. miRNAs with <10 counts in any sample were excluded and Bayesian shrinkage was applied on the estimates using the ’apeglm’ package (v1.28.0) 17. Because RNA input differed substantially across days 0, 4, and 10, differential expression was analysed separately at each time point using the same models as for tissue RNA-seq (see BRB-seq data analysis methods). Differentially expressed plasma miRNAs were identified using adjusted P < 0.1.

BRB-seq of ten peripheral organs. Using the same mouse cohort as for the plasma quadri-omics main experiment ten days after treatment and following a 5 hour fast, interscapular BAT, perigonadal WAT, liver, pancreatic islets, kidney, hypothalamus, jejunum, duodenum, ileum, and gastrocnemius muscle were collected (n=4 for each condition and each organ). For pgWAT three mice injected with 120ng DT had complete WAT depletion leaving no tissue for RNA analysis. The number of pancreatic islets isolated on average were 237, 130, 48, 25, 203, 107 for 0ng, 5ng DT, 15ng DT, 120ng DT, PBS pump, S961 pump, respectively. For RNA extraction, RNeasy lipid tissue mini kit (Qiagen 1023539) was used for pgWAT and iBAT, RNeasy plus micro kit (Qiagen 74034) for pancreatic islets and RNeasy Plus Universal Mini Kit (Qiagen 73404) for all other organs. Sequencing was performed by the Alithea Genomics in Lausanne, Switzerland. Library preparation and sequencing was performed using highly multiplexed 3′-end bulk RNA barcoding and sequencing (MERCURIUSTM BRB-seq service) 18. For samples of pancreatic islets the high sensitivity low-input BRB-seq protocol was used. The generation of bulk RNA Barcoding and sequencing (BRB-seq) libraries was performed using the MERCURIUSTM BRB-seq library preparation kit for Illumina and following the manufacturer’s manual (Alithea Genomics, #10813). The library was sequenced on an AVITI from Element Biosciences. We applied STARsolo v2.7.9a 19 to align and quantify the raw barcodes RNA-seq reads against the mus musculus GRCm38 (Ensembl release 102) genome. Utilizing the parameters “--soloUMIdedup NoDedup 1MM_Directional”, and “--quantMode GeneCounts”, we generated raw and UMI-deduplicated count matrices, opting for non-deduplicated counts for subsequent analyses.

BRB-seq data analysis. Mitochondrial genes were excluded. PCA was conducted on variance-stabilized log-transformed counts, calculated using DESeq2. Based on PCA and expression of intestinal markers (e.g. GATA4, S100g), 14 misclassified Ileum and Jejunum samples were identified and removed, resulting in sample size below 4 for some conditions, see Supplementary tables 1 and 2. Differential expression analysis was performed with DESeq2. Genes with fewer than 10 counts in at least 4 samples, or with mean expression < 40 RPM in both treated (S961 or 120ng DT) and control groups (0 ng DT or PBS) were excluded. For β-cell ablation, gene expression was modelled as a function of DT dose treated as a continuous variable. For the S961 experiment, treatment was modelled as a binary variable (S961 vs PBS pump). Bayesian shrinkage was applied to the estimates using the ‘lfcShrink’ function in DESeq2 with the ’apeglm’ algorithm 17. Differentially expressed genes were defined as those with adjusted P < 0.05. Additional analyses modelled β-cell ablation as a categorical variable, with treatment coefficients representing log2 fold-changes relative to controls.

Curated gene sets. The lipid droplet gene set was derived from the lipid droplet organisation GO term 0034389 and refined based on literature review, yielding 70 genes. The membrane gene set was generated by retaining genes annotated as receptors from GO term 0016020, retaining genes in the transmembrane transporter activity term from GO:0022857, and all Tspan and Slc genes present in our dataset, resulting in 3651 unique genes. Genes with mean BAT expression ≥40 RPM in any treatment group, |log2FC| ≥ log2 (1.25) and adjusted P < 0.05 in the 120 ng DT group versus control were retained (158 genes), manually curated to remove genes incorrectly labeled as membrane proteins. Curated lipid metabolism (260 genes) and glucose homeostasis (117 genes) gene sets were assembled manually based on canonical biochemical pathways and focusing on their main enzymes. The same cutoffs mentioned above were applied and retained genes were visualized for each subset.

Feature set enrichment analyses. Gene set enrichment analysis (GSEA) 20 was performed to identify coordinated changes within predefined feature sets (genes, proteins or lipids). Features were ranked by signed -log10(p-value), where the sign was determined by the treatment x time interaction coefficient from the continuous model. For proteomics and transcriptomics, gene sets from the mouse GO:BP and GO:MF subcollections (Gene Ontology Consortium, 2021) were analysed using the ‘clusterProfiler’ and ‘org.Mm.eg.db’ R packages (version 4.14.6 and 3.20.0). For lipidomics, lipid classes were used as the feature sets analysed using the ‘fgsea’ R package (version 1.32.0).

Over-Representation Analysis (ORA). ORA was performed to identify GO Biological Processes enriched among β-cell ablation-specific or shared β-cell ablation/S961 markers using the ‘clusterProfiler’ and ‘org.Mm.eg.db’ R packages (version 4.14.6 and 3.20.0). Metabolite ORA was performed in MetaboAnalyst 6.0 using Mus musculus KEGG pathways. Enrichment was assessed with a hypergeometric test, using all metabolites measured in the targeted metabolomics dataset as the background.

β-cell ablation/ S961 marker identification. To classify molecules as β-cell ablation-specific, S961-specific, or shared between both treatments, we applied a combination of statistical significance and effect-size criteria. Candidate markers were first required to satisfy the significance criteria described above. For β-cell ablation datasets, significance was accepted if a feature was significant in at least one of the following analyses: (i) the continuous-dose β-cell ablation model, (ii) both the 15 ng and 120 ng DT groups versus controls in the categorical-dose model, or (iii) the continuous-dose model excluding the 120 ng DT group. For WAT RNA-seq, only the models excluding the 120 ng DT group were used because this group contained a single sample. For S961 datasets, significance was evaluated using the corresponding S961 model. miRNA analyses were performed using day 10 models only.

β-cell ablation-specific markers were defined as features that: 1) met the β-cell ablation significance criteria; 2) showed a large effect in β-cell ablation (120ng DT at day 10) :|log2FC| ≥ log2(1.5) for plasma datasets; |log2FC| ≥ log2(1.6) for tissue transcripts and BAT lipids; 3) showed little or no response in S961 at day 10 :|log2FC| < log2(1.5) for plasma datasets; |log2FC| < log2(1.6) for tissue transcripts and BAT lipids; 4) were not significant in the S961 model; and 5) exhibited a larger response in β-cell ablation than in S961: for plasma proteins, lipids and metabolites, |log2FC| ≥ log2(1.5) between the 120 ng DT and S961 groups. For tissue transcripts and BAT lipids, |log2FC120DT| − |log2FCS961| ≥ 0.5.

Shared β-cell ablation and S961 markers were defined as features that: 1) met the β-cell ablation significance criteria; 2) met the S961 significance criteria, for tissue transcripts and BAT lipids only (for plasma omics, significance was only required in the β-cell ablation model); 3) showed a large effect in both β-cell ablation (120ng DT) and S961 at day 10 (|log2FC| ≥ log2(1.5) for plasma datasets; |log2FC| ≥ log2(1.6) for tissue transcripts and BAT lipids); 4) changed in the same direction in both treatments. For plasma proteins, lipids and metabolites, an additional requirement was that the difference between β-cell ablation and S961 remained modest: |log2FC120DT–S961| < log2(2).

S961-specific markers were defined using criteria reciprocal to those used for β-cell ablation-specific markers. Features were required to: 1) meet the S961 significance criteria; 2) show a large effect in S961 at day 10 (|log2FC| ≥ log2(1.5) for plasma datasets; |log2FC| ≥ log2(1.6) for tissue transcripts and BAT lipids); 3) show little or no response in β-cell ablation 120ng DT at day 10 (|log2FC| < log2(1.5) for plasma datasets; |log2FC| < log2(1.6) for tissue transcripts and BAT lipids); 4) fail to meet β-cell ablation significance criteria; and 5) exhibit a larger response in S961 than in β-cell ablation. For plasma proteins, lipids and metabolites: |log2FC| ≥ log2(1.5) between the S961 and 120 ng DT groups. For tissue transcripts and BAT lipids: |log2FCS961| − |log2FC120DT| ≥ 0.5.

Interscapular BAT targeted lipidomics. Using the same mouse cohort as for the plasma quadri-omics main experiment, ten days after treatments and following a 5 hour fast, interscapular BAT was collected for analysis.

Analysis was performed in the Metabolomics and Lipidomics platform of the University of Lausanne. Complex lipids were quantified using high-coverage, stable isotope dilution liquid chromatography-tandem mass spectrometry approach. BAT samples (10 mg) were extracted with isopropanol (IPA, 125µL) 4 pre-spiked with the internal standard (IS) mixture containing 75 isotopically labeled lipid species (with multiple representatives per lipid class, with varying fatty acid composition). The resulting extract was analysed by hydrophilic interaction chromatography coupled to electrospray ionization tandem mass spectrometry approach (HILIC ESI-MS/MS) in positive and in negative ionization mode and reversed phase C30 chromatography coupled to tandem mass spectrometry (RPLC-MS/MS), using a TSQ Altis LC-MS/MS system (Thermo Scientific), as previously described 2 . Raw LC-MS/MS data were processed using the Trace Finder Software (version 4.1, Thermo Fisher Scientific). The lipid abundance is reported as estimated concentration using a mixture of internal standards (IS) spiked at known concentration and designed to correct for the differences in ionization and fragmentation efficiency depending on the fatty acid chain length and degree of unsaturation 15.

BAT targeted lipidomics data analysis. Values below the detection limit (<1×10⁻⁶) were replaced with the minimum detected value. Z-score normalization was applied for PCA only. Lipid abundances (nmol/g protein) were analysed using linear models with the same designs as the BRB-seq analyses, here using the lm() function in R. Significant lipids were defined as those with adjusted P < 0.05. For fatty acyl chain analysis, each lipid species was decomposed into its constituent acyl chains (e.g., 1 nmol of PG 16:0_18:2 contributes 1 nmol each of 16:0 and 18:2). Acyl chains were classified as saturated (SFA), monounsaturated (MUFA), or polyunsaturated (PUFA) based on the number of double bonds, and abundances were summed within lipid classes and treatment groups, and averaged across mice. Lipids were also grouped by total number of fatty acyl chain carbon atoms or double-bond content based on lipid nomenclature, and abundances were summed and averaged across mice. Lipid classes were assigned according to the primary lipid annotation (e.g., PE for “PE 18:1_22:6 &/or PE(O-19:1/22:6) &/or PE(P-19:0/22:6)”).

Statistical analyses. For one-way ANOVA, all bar graphs of physiological, metabolic and histological analyses, unless indicated, were analysed by Brown-Forsythe and Welch’s ANOVA followed by Dunnett’s T3 multiple-comparisons test versus the corresponding control using GraphPad Prism v.9.0 software. All time-course trajectories of plasma molecules, unless indicated, were analysed by two-way repeated measures ANOVA using time and DT dose or S961 treatment as factors. For each treatment, the time × treatment interaction was tested against the 0-ng DT control or the PBS control to assess whether abundance dynamics differed from control over time. These comparisons were planned a priori; therefore, no multiple-comparison correction was applied. All omics statistical analyses were performed using Bioconductor packages in R (version 4.4.1). Adjusted P-values were calculated using the Benjamini-Hochberg false discovery rate procedure, unless specified otherwise.

